# Major Role of Mitochondrial Function Is Revealed by Profiling the *Chlorocebus sabaeus* Genome for Aflatoxin Resistance

**DOI:** 10.64898/2026.12.20.775506

**Authors:** Bharti Sangwan, Abderrahmane Tagmount, Isabella Atteck, Pawel Jaruga, Chris D. Vulpe, Michael Fasullo

**Affiliations:** Department of Nanoscale Science and Engineering University at Albany, 257 Fuller Road, Albany, New York 12203; Center for Environmental and Human Toxicology, Department of Physiological Sciences, College of Veterinary Medicine, University of Florida, Gainesville 2015 SW 16th Ave, Gainesville, FL 32608; Biomolecular Measurement Division National Institute of Standards and Technology 100 Bureau Drive, Gaithersburg, MD 20899

**Author notes:** Web Taxonomy List: Bioinformatics, Cell measurements, Genome editing, Genomics, Molecular Characterization, Environmental Health, Cancer.

## Abstract

Aflatoxin B1 (AFB_1_) is a class I carcinogen and a potent known hepatocarcinogen. The bioactivated epoxide derivative generates mutagenic DNA adducts. We identified mammalian genes which modulate AFB_1_ sensitivity and resistance using genome wide Clustered Regularly Interspaced Short Palindromic Repeats (CRISPR) Knock-out (KO) screening in green monkey kidney epithelial (VERO-E6) cells. We observed that VERO-E6 cells expressed CYP3A4, which is a primary enzyme in the bioactivation of AFB_1_, and measured AFB_1_-associated DNA adducts. We exposed VERO-E6 KO mutant library to 200 nmol/L AFB_1_ for 7 d and 14 d and identified 55 common sensitivity genes, including genes involved in AFB_1_ bioactivation (POR, CYP3A4) and senescence (SMARCD1, BACH1, CDKN1) and twelve common resistance genes, including those that function in DNA replication stress (RFC3, MCM3) and in mitochondrial gene expression (MPRL41, MRPL17, MRPL57, MRPL34, MRPS24, MRPS9). The library screen thus indicated that AFB_1_ resistance was largely conferred by mitochondrial function, and found that pretreatment with rotenone, a potent inhibitor of electron transport, confers AFB_1_ sensitivity. In turn, AFB_1_ exposure leads to a rapid reduction in mitochondrial potential. After AFB_1_ exposure, mitochondrial DNA accumulated more AFB_1_-associated DNA adducts per DNA base pair, including the AFB_1_-N^7^-guanine (AFB_1_-N^7^-Gua) and 8,9-dihydro-8-(2,6-diamino-4-oxo-3,4-dihydropyrimid-5-yl-formamido)-9-hydroxyaflatoxin B_1_ (AFB_1_-FapyGua), than genomic DNA. **Impact:** Our studies thus underscore that mitochondrial DNA is a target of CYP-activated AFB_1_, which leads to AFB_1_-associated cytotoxicity. These observations will further focus efforts on how mitochondrial genome instability can result in acute inflammatory responses and nuclear genomic instability.

## INTRODUCTION

Aflatoxin B1 (AFB_1_) is classified as a class 1 carcinogen by the International Agency for Research on Cancer (IARC, 1987) and is a causative factor in immunodeficiencies, stunted growth in children, neurological deficiencies, and hepatocellular carcinoma (HCC) **(for review, see Dhakal et al., 2025).** While the mycotoxin is endemic in large parts of Asia and Africa due to Aspergillus crop contamination **(Kinyenje et al., 2023),** it also impacts temperate zones during weather extremes **(Yu et al., 2022).** An estimated 4.5 billion people worldwide are exposed to aflatoxins **(Jallow et al., 2021).** However, AFB_1_-associated toxicity is highly variable across populations; key factors include infection with hepatitis B and C viruses, alcoholism, and genetics.

The variability in AFB_1_-associated toxicity and carcinogenicity is partially attributed to inter-individual differences in bioactivation, subsequent detoxification, and DNA repair **(Chen et al., 1996; Wojnowski, et al. 2004, for review, see Mohamed et al., 2024).** AFB_1_ is metabolically activated by cytochrome P450 (CYP) genes, including *CYP1A2* and *CYP3A4* **(Gallagher et al., 1994; Kamdem et al., 2006, Lootens et al., 2022),** forming an unstable epoxide intermediate, which can be detoxified by glutathione S-transferases and epoxide hydrolase. The epoxide can also react to form DNA, RNA, and protein adducts. The AFB_1_-associated DNA adducts include the unstable AFB_1_-N^7^-guanine (AFB_1_-N^7^-Gua) and the subsequent two diastereomers of the imidazole ring-opened 8,9-dihydro-8-(2,6-diamino-4-oxo-3,4-dihydropyrimid-5-yl-formamido)-9-hydroxyaflatoxin B_1_ (AFB_1_-FapyGua) adducts **(Smela et al., 2002).** AFB_1_-associated mutagenic signatures are found in both model organisms and human cancers, characterized by G to T transversions **(Shen and Ong, 1996; Huang et al., 2017; Chawanthayatham 2017).** In addition, activated AFB_1_ causes oxidative stress and subsequent lipid peroxidation **(Shen et al., 1994, Wang et al., 2024).** Acute high dose AFB_1_ exposures are associated with mitochondrial failure and cytotoxicity (**Moloi et al., 2024**), while chronic low dose exposures are mutagenic and are associated with HCC **(Rayapati, et. al., 2025).** Epidemiological studies identified possible human genetic risk factors for AFB_1_-associated liver cancer related to bioactivation and DNA damage repair. These risk factors include polymorphic alleles in bioactivation genes, such as *CYP3A5* **(Wojnowski, et al. 2004),** and in detoxifying genes, such as glutathione S-transferases (*GSTs*) **(Chen et al., 1996)** and epoxide hydrolase (*EPX*) genes. Similarly, polymorphisms in DNA repair genes involved in nucleotide DNA excision repair (*XPA*) and recombinational repair, including *XRCC3* **(Avadanei, et al., 2018, Long et al., 2008),** impact HCC risk. Allelic variants in base excision repair (BER) genes may also be a factor, considering that *NEIL1* allelic variants are over-represented in HCC patients from Qidong province in China, where exposure to AFB_1_ is common **(Zuckerman et al., 2023).** However, epidemiological studies are limited due to small population sizes and likely underestimate the number of genes in which polymorphisms modify resistance and sensitivity to AFB_1_ .

Model organisms have identified additional genes that modulate AFB_1_ sensitivity and resistance. For example, mice with targeted disruption of the endonuclease eight like protein gene (*Neil1*) are more sensitive to AFB_1_ **(Tomar et al., 2021; Vartanian et al, 2017).** Screens for AFB_1_ resistance in a deletion library of budding yeast expressing selected human CYP isoforms in AFB_1_ metabolism identified genes that participate in mitochondrial DNA repair, nucleotide excision repair (NER), and recombinational repair **(St John et al., 2020).** Of particular interest from these screens was identification of a novel pathway involved in DNA damage tolerance, involving the SHU complex **(Bernstein et al., 2011).** However, no genome wide screens have been carried in mammalian organisms to identify potential genetic risk factors.

We therefore conducted a genome wide CRISPR screen in the VERO-E6, a kidney epithelial cell line derived from *Chlorocebus sabaeus* (African Green Monkey), to systematically identify genetic factors that modulate AFB_1_ resistance and sensitivity. We chose VERO-E6 due to previous work demonstrating AFB_1_ sensitivity **(Golli-Bennour et al., 2010; Corcuera et al., 2015),** transcriptional expression of xenobiotic-activating CYP genes (**Nwabufo et al., 2023; Sangwan et. al., 2026),** and the similarities of the *C. sabaeus* and *Homo sapiens* genomes (**Warren et al., 2015).** In addition, we had previously developed a genome wide CRISPR knockout library in an all-in-one Lentiviral vector **(Grodzki et al., 2022).** The predicted *C. sabaeus* CYP3A4, CYP3A5, and CYP3A16 proteins contain conserved high-affinity binding sites in the active sites for the bioactivation of AFB_1_ to genotoxic metabolites **(Sangwan et al., 2026).** We carried out the CRISPR screens in VERO-E6 cells that were transduced with the custom genome wide *C. sabaeus* library and subsequently exposed to 200 nmol/L AFB_1_ for 7 d and 14 d.

## MATERIALS AND METHODS

### Chemicals and media

AFB_1_ was purchased from Sigma and dissolved in dimethyl sulfoxide (DMSO) at a concentration of 10 mg/mL and stored at 4 °C. DMSO, trypsin, puromycin, and staurosporine were purchased from Sigma Co. Cell culture reagents were purchased from MidSci, Co., and CellTreat, Co. Standard yeast culture media included SC-LEU (synthetic complete lacking leucine) and YPD (yeast extract, peptone, dextrose), as previously described **(Sherman, 2002).**

### Cell lines, viability, and chromatin condensation assays

VERO-E6 cells were purchased from the American Type Culture Collection (ATCC). Cells were cultured in DMEM high glucose, 5 % Fetal Bovine Serum, and penicillin/streptomycin and incubated at 37 °C, 5 % CO_2_. Cell viability was determined using trypan blue staining (0.4 %, 1:1), and dead cells were visually counted using a hemacytometer. For Hoechst staining, cells were fixed with 4 % paraformaldehyde for 15 min at room temperature, followed by three phosphate-buffered saline (PBS) washes. Permeabilization was performed using 0.1 % Triton X-100 for 5 min at room temperature, after which cells were washed with PBS. Nuclei were stained with 1 µg/mL Hoechst stain for 15 min in the dark at room temperature, followed by three PBS washes. Stained cells were imaged using an EVOS fluorescence microscope, and condensed chromatin was identified by concentrated fluorescence.

### Mitochondrial DNA Preparation

Mitochondria were prepared using a Dounce homogenizer, as previously described **(Dounce et al., 1955).** Mitochondria were resuspended in cold (4 °C) extraction buffer (0.02 mol/L) Tris-HCl, pH 7.8, 0.02 mol/L ethylenediaminetetraacetic (EDTA), 0.15 mol/L NaCl, 1 % SDS) in volume per weight ratio of 100 µL of buffer per mg of mitochondrial pellet. The mitochondrial suspension was then incubated at 55 °C for 15 min to 30 min to ensure complete lysis of the membranes, followed by the addition of proteinase K (final concentration 0.1 mg/mL to 0.2 mg/mL) and incubated for an additional 15 min to 30 min at 55 °C. An equal volume of phenol-chloroform-isoamyl alcohol (25:24:1), mix thoroughly, and centrifuge at 12 000 x g for 5 min. The aqueous phase (top layer) was then transferred to a new tube, and DNA was precipitated after the addition of 0.2 mol/L ammonium acetate and two volumes of cold 100 % ethanol.

### Quantifying AFB_1_-associated DNA adducts

AFB_1_ is bioactivated as shown in Figure 1. To detect AFB_1_-associated DNA adducts, approximately 2 × 10^7^ cells were cultured in each T75 flask and exposed to 200 nmol/L AFB_1_ for 2 h, 4 h, 16 h, 24 h, 36 h, 48 h, and 72 h. After exposure, cells were washed twice with PBS, trypsinized, washed with PBS, and then flash frozen at -80 °C. Genomic DNA was isolated using a magnetic bead-based method according to the manufacturer’s instructions (Gen Find V3, Beckman Coulter). Briefly, cell pellets were lysed in proprietary lysis buffer, and DNA was captured by binding to paramagnetic beads in the presence of binding buffer. DNA was precipitated in the presence of 0.1 mol/L NH₄CH₃CO₂ in 70 % ethanol and resuspended in 70 % ethanol. DNA was then quantified and acid hydrolyzed. DNA adducts were quantified by liquid chromatography, mass spectrometry, as described **(Jaruga et al., 2023).** AFB_1_-associated DNA adducts (AFB_1_-N^7^-Gua, trans-AFB_1_-FapyGua, and total adducts) were quantified in genomic DNA and mitochondrial DNA at multiple time points following exposure to 200 nmol/L AFB_1_. Data are presented as mean ± SEM from three independent biological replicates (n = 3). To evaluate changes over time within each DNA compartment, statistical significance was initially assessed using one-way analysis of variance (ANOVA) followed by Dunnett’s post-hoc test, with each time point compared to the 2 h baseline. To directly compare adduct levels between genomic and mitochondrial DNA at each time point, Welch’s two-tailed t-test was performed, which does not assume equal variance between groups. These comparisons were conducted independently for each adduct type (AFB_1_-N^7^-Gua, trans-AFB_1_-FapyGua, and total adducts). Statistical significance was defined as *P* < 0.05. **(Motulsky et al; 2018).**

**Figure 1:**
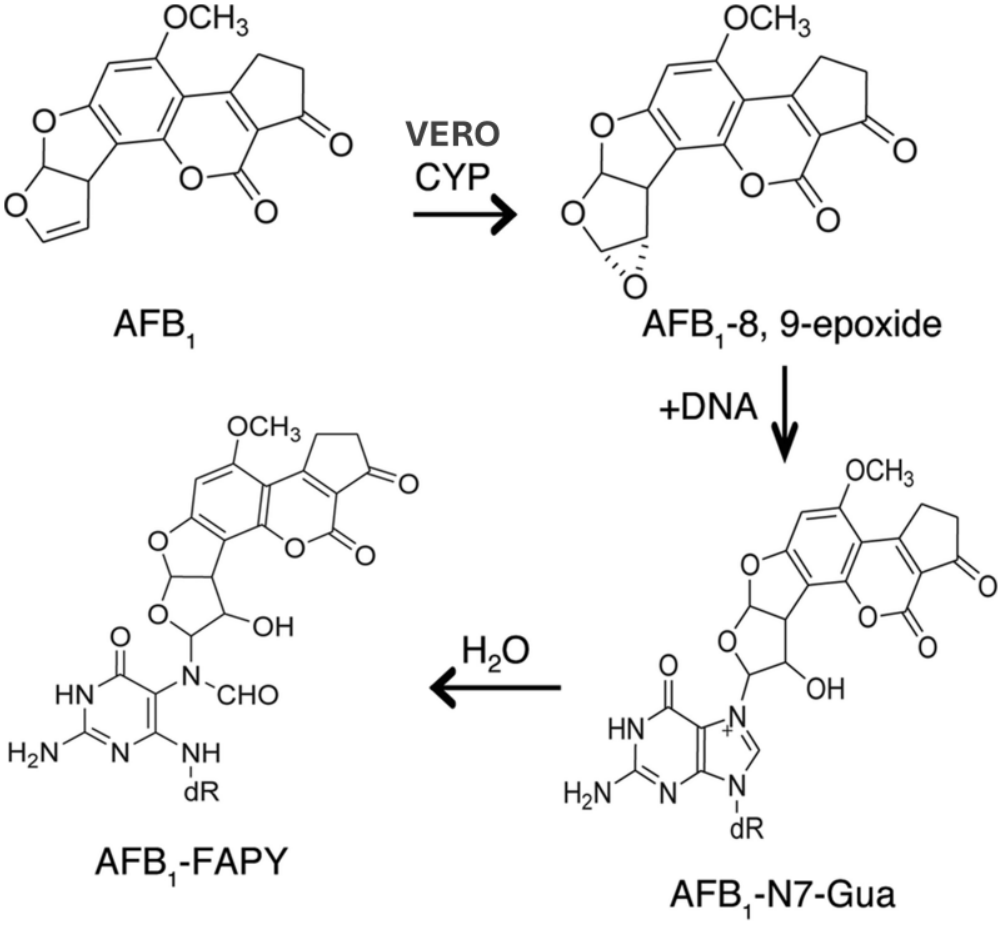
Metabolic activation of AFB₁ in VERO cells, leading to the formation of AFB₁-DNA adducts (AFB₁-N^7^-Gua and AFB₁-FAPY) via CYP-mediated epoxidation. CYP enzymes, including CYP3A4, CYP3A5, and CYP3A7, catalyze the formation of the reactive intermediate, AFB_1_ exo-8,9-epoxide. This epoxide reacts with the N^7^ group of guanine, yielding the unstable 8,9-dihydro-8-(N^7^-guanyl)-9-hydroxyaflatoxin B1 (AFB₁-N^7^-Gua) adduct. In the presence of H_2_O, AFB₁-N^7^-Gua converts to the AFB1-formamidopyrimidine (AFB₁-FAPY) DNA adducts. Figure was adapted from Smela et al., 2002.

### Western blots

Expression of CYP3A4 in yeast and mammalian cells was determined by Western blots. Yeast cells (YB437) containing pMA91-CYP3A4 **(Li et al., 2009)** were inoculated in SC-LEU medium, and yeast cells, lacking pMA91-CYP3A4 (YB427), were inoculated in YPD medium **(Fasullo et al., 2017).** Log phase cells (A_600_ = 0.5 to 1) were lysed by agitation with glass beads, and protein extracts were concentrated by trichloroacetic acid (TCA) precipitation, as previously described by **Foiani et al. 1994.** VERO cells were washed 1x with PBS, centrifuged to collect the cell pellet, and resuspended in 500 µL of lysis buffer containing 1 % Triton X-100, 0.1 % SDS, 0.05 mol/L Tris (pH 8), and 0.001 mol/L EDTA. The cell suspension was sonicated for 10 s, then incubated on ice for 30 min. Soluble proteins were recovered by centrifugation at 12 879 RCF for 10 min, and the protein concentration was determined using the Bradford Assay. Proteins were separated on 10 % acrylamide / 0.266 % bis-acrylamide gels and transferred to nitrocellulose membranes. Human CYP3A4 was detected by Western blot using 1:1000 diluted mouse monoclonal anti-CYP3A4 (Invitrogen LSC169171) and a 1:10 000 diluted secondary goat anti-mouse antibody conjugated with horseradish peroxidase (Santa Cruz Biotechnology: 10 sc-2005). Signal was detected by chemiluminescence using Thermo Fisher SuperSignal West Femto Maximum Sensitivity Substrate. Precision Plus Protein Western C Blotting Standards (Bio-Rad) were used for molecular weight standards.

### Mitochondrial Membrane Potential (MMP) Assay

To monitor changes in MMP, we stained the cells with MitoTracker CMX ROS (Molecular Probes, M-7512). Cells were treated with different concentrations of AFB_1_ over different periods of time, washed with PBS, and stained with 200 nmol/L MitoTracker dye for 45 min at 37 °C. Following dye incubation, cells were fixed with ice-cold methanol for 15 min at -20 °C and rinsed three times with PBS. Finally, nuclei were stained with 300 nmol/L 4′,6-diamidino-2-phenylindole (DAPI) at room temperature for 5 min and imaged with EVOS microscopy. ImageJ software was used to quantify fluorescence.

### Quantitative Reverse Transcription-quantitative Polymerase Chain Reaction (RT-qPCR)

Total RNA was isolated from cells using the TRIzol extraction method. Briefly, cells were cultured in T75 flasks until approximately 80 % confluency. Independent flasks were then treated with DMSO (vehicle control), 200 nmol/L AFB_1_, or left untreated for 24 h. Following treatment, the culture medium was aspirated, and cells were washed twice with ice-cold PBS. Cells were subsequently trypsinized, collected by centrifugation, and washed with nuclease-free water. Cell pellets (8 × 10⁶ cells to 10 × 10⁶ cells) were resuspended in 1 mL of TRIzol reagent for RNA extraction. Cells were then lysed by the addition of 100 µL of 0.5 mm glass beads and homogenization by beating for 5 min in a Next Advance Bullet Blender bead beater. The lysate was allowed to stand for 5 min at room temperature, followed by centrifugation at 300 × g for 3 min. Phase separation was achieved by addition of 200 µL of chloroform, followed by a 15 s vortex and an incubation at room temperature for 3 min. The lower aqueous phase was extracted and transferred to a new microfuge tube. To precipitate RNA, 0.5 mL of isopropyl alcohol was added, and the mixture was allowed to incubate at room temperature for 10 min. RNA was pelleted by centrifugation at 12 000 × g for 10 min at 4 °C. Supernatant was removed, and the pellet was washed with 1 mL of 75 % ethanol and vortexed for 15 s. RNA was pelleted from 75 % ethanol by centrifugation for 5 min at 7500 × g at 4 °C. The ethanol wash step was repeated, and the resulting RNA pellet was then air-dried for 10 min. The pellet was then dissolved in 50 µL DNase/RNase free water. RNA was quantified with a Nanodrop 1000. Quantitative RT-PCR was performed using the Power SYBR Green RNA-to-CT One-Step Kit (Applied Biosystems, Lot# 1707101) on a StepOnePlus Real-Time PCR System (Applied Biosystems), with 300 ng of RNA loaded per well. Each reaction was set up in a 20 µl volume in a 96-well plate according to the kit’s protocol. The cycling conditions were as follows: 48 °C for 30 min (1 cycle, reverse transcription), 95 °C for 10 min (1 cycle, initial denaturation), 50 cycles of amplification (95 °C for 15 s, 56 °C for 15 s, 60 °C for 1 min), and one cycle of final extension (60 °C for 10 min, 1 cycle). CYP3A4 cDNA was amplified using primers AAACAAAAGCACCGAGTGGA (forward) and GGAGAGTGGTGCTAGTTGTG (reverse). CYP3A7 cDNA was amplified using primer ACTGTCTACAGCCTGTGCCTGG (forward) and TGAGCTCTAGAGAGGGCACTT (reverse).

### Preparation of CRISPR KO mutant Library and Computer formulation for processing the data

We used a custom genome-wide *C. sabaeus* CRISPR Knockout library (Vervet Library) targeting 19 053 genes prepared in LentiCRISPRv2 as previously described **(Grodzki et al., 2022).** The Vervet library was transduced at 0.4 multiplicity of infection (MOI) into 10^8^ VERO-E6 cells (500 × coverage), and the mutant pool was isolated by puromycin selection (5 µg/mL). After selection, the pool was propagated to obtain a sufficient number of cells for the experimental and control replicates (30 ×10^6^ cells per replicate for 500 × coverage). Three replicate samples of 30 ×10^6^ cells were taken, which represent the beginning-time (t_0_) starting mutant pool after puromycin selection. Subsequently, three replicates each of 30 × 10^6^ cells were exposed to either 200 nmol/L AFB_1_ or DMSO. Every third day, the control and exposed cells in each replicate were trypsinized, ≈30 ×10^6^ were replated, and re-exposed to either 200 nmol/L AFB_1_ or DMSO. Representative cell samples (30 × 10^6^ cells) were taken after 7 d (t_7_) and 14 d (t_14_) for each exposure condition and frozen at - 80 °C for later genomic DNA extraction. Genomic DNA was extracted from frozen cell pellets (t_0_, t_7_, and t_14_) using the Quick-DNA Midiprep Plus Kit (Zymo Research, Cat #D4075) following the manufacturer’s manual. The sgRNA regions were then amplified and indexed for Illumina sequencing using a one-step PCR method using a common forward primer containing the Illumina P5 adapter and a reverse primer containing the Illumina P7 adapter and a unique 8-base index specific for each sample (Supplementary Table 1). For each sample, ten 100 µL PCR reactions were carried out using the NEB Next High-Fidelity 2X Master Mix Kit (New England Biolabs) with 0.5 μmol/L of forward and reverse primers, and 10 μg of DNA template per reaction with the following program: an initial denaturation at 98 °C for 3 min, followed by 24 cycles: denaturation at 98 °C for 10 s, annealing at 60 °C for 15 s and extension 72 °C for 25 s, and a final extension at 72 °C for 2 min. The 256 bp amplicons were quantified on a 2 % agarose gel stained with SYBR Safe (Invitrogen), using the Gel Doc quantification software (Bio-Rad). Amplicons were first pooled in an equimolar fashion and then gel-extracted using the PureLink Quick Gel Extraction Kit (Thermo Fisher Scientific). The pooled amplicons were paired-end sequenced (150 cycles) by Novogene America (Davis California) using a Novaseq X sequencer (PE 150 cycles). Fastq files were analyzed using Model-based Analysis of Genome-wide CRISPR/Cas9 Knockout (MAGeCK) **(Li et al., 2014)** implemented a web-based version hosted on https://usegalaxy.org. The sgRNA count tables were generated using the MAGeCK count module (Supplementary Tables 2). Significant changes in sgRNA abundance between t_0_ and t_7,_ t_0,_ and t_14_ were computed using the MAGeCK test module.

## RESULTS

### VERO-E6 cells express CYP3A4, and AFB_1_-associated DNA adducts can be detected 2 h after exposure

We assessed the sensitivity of VERO-E6 to AFB_1_ to determine appropriate exposure conditions for subsequent studies. We carried out the exposures (**Figure 2**) in standard culture media with glucose as the primary carbon source, and cell viability was determined after six, ten, and 14 d of exposure. At the highest AFB_1_ concentration (200 nmol/L), approximately 20 % and 90 % of the cells lost viability after 6 d and 14 d of exposure, respectively. Consistent with previous studies that AFB_1_ exposure induces apoptosis **(Chen et al., 2023),** we observed condensed chromatin and blebbing in 48 % of the cells (72/150) after 48 h of 200 nmol/L AFB_1_ exposure, while no condensed chromatin was observed in untreated cells (0/150) or cells exposed to DMSO alone (0/150). 1 µmol/L staurosporine, used as a positive control for inducing apoptosis, resulted in condensed chromatin in 51 % of cells treated for 12 h. (Supplementary Figure 1).

**Figure 2.**
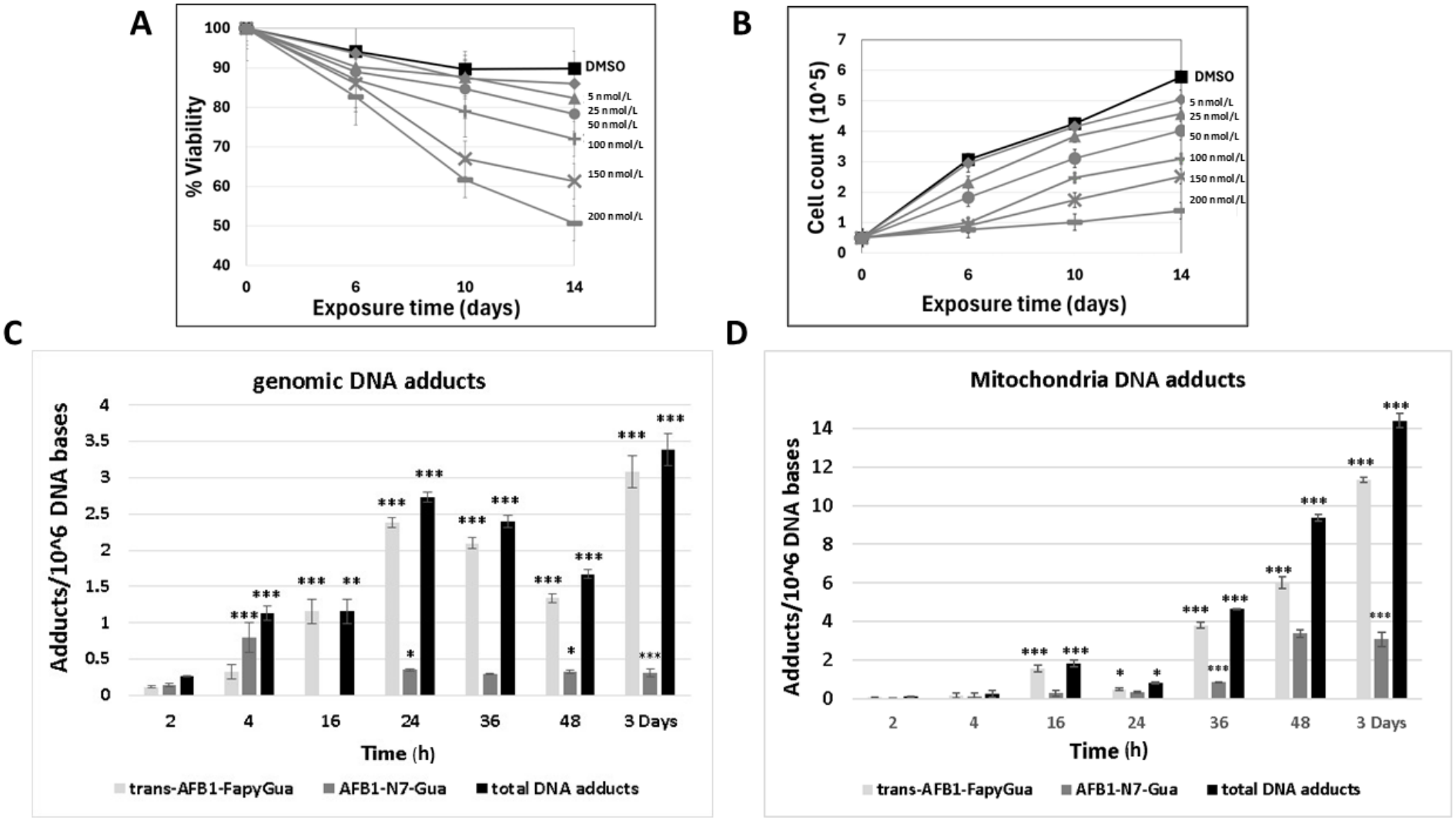
AFB_1_ reduces VERO cell viability and proliferation, and induces DNA adducts in genomic and mitochondrial DNA. (A, B) VERO cells were exposed to increasing concentrations of AFB_1_ (5 nmol/L to 200 nmol/L) for up to 14 d. AFB_1_ caused a dose- and time-dependent reduction in cell viability (A) and total cell count (B) compared to DMSO-treated controls. To confirm metabolic activation of AFB_1_ in VERO cells, we quantified AFB_1_-associated DNA adducts in genomic (C) and mitochondrial DNA (D) following treatment with 100 nmol/L and 200 nmol/L AFB_1_ for the indicated times. Both AFB_1_-N^7^-Gua and AFB_1_-FapyGua adducts were detected, with levels increasing over time and with higher doses. Notably, AFB_1_-FapyGua adducts remained stable in genomic DNA after 16 h, indicating persistent DNA damage. Data represent mean ± SEM (n = 3, biological replicates). Statistical significance was determined by one-way ANOVA followed by Dunnett’s post-hoc test comparing each time point to the 2 h baseline. *p < 0.05, **p < 0.01, ***p < 0.001 versus 2 h.

As AFB_1_ requires bioactivation for cytotoxicity, the observed sensitivity suggests that VERO cells are capable of bioactivation. We identified both the AFB_1_-N^7^-Gua and the AFB_1_-FapyGua adducts after exposure to 200 nmol/L AFB_1_ for 2 h and 4 h (**Figure 2**). After 4 h of 200 nmol/L AFB_1_ exposure, the total number of DNA adducts increased about four-fold, but the ratio of AFB_1_-N^7^-Gua adducts to AFB_1_-FapyGua adducts decreased about two-fold, in comparison to 2 h exposure. After 72 h, the maximum number of DNA associated adducts we observed after a single exposure was 3.4 adducts per 1000 kb. While the overall number of DNA adducts per base pair increased in a time-dependent manner (P < 0.05), the number of AFB_1_-N^7^-Gua adducts did not increase over the three-day period, and the ratio of AFB_1_-N^7^-Gua adducts to total adducts showed a decline. The decrease in the ratio of AFB_1_-N^7^-Gua adducts to total adducts is consistent with rapid hydrolysis of the AFB_1_-N^7^-Gua adducts **(Busby and Wogan, 1984),** and/or removal by NER **(Wu et al., 2024).** The increase in AFB_1_-associated with exposure time also correlated with the loss of viability (**Figure 2**).

DNA adducts in AFB_1_-exposed cells are consistent with metabolic activation by CYP genes. RT-PCR measurements indicated that *CYP3A4* (Figure 3), *CYP3A7* (Figure 3), and *CYP3A5* (**Sangwan et al., 2026**) are all expressed in VERO-E6 cells while *CYP3A4* and *CYP3A7* mRNA levels increased after AFB_1_ exposure (Figure 3). AFB_1_-induced transcription of the homologous genes was previously observed in human HepG2 cells **(Ratajewski et al., 2011).** CYP3A4 is the primary enzyme involved in bioactivation of AFB_1_ in human liver cell lines **(Kamdem et al., 2006)**, and we confirmed CYP3A4 protein expression in VERO cells (**Figure 3**) by western blot. **(Figure 3)** which likely plays a similar role in the metabolic activation of AFB_1_ as in human cells.

**Figure 3:**
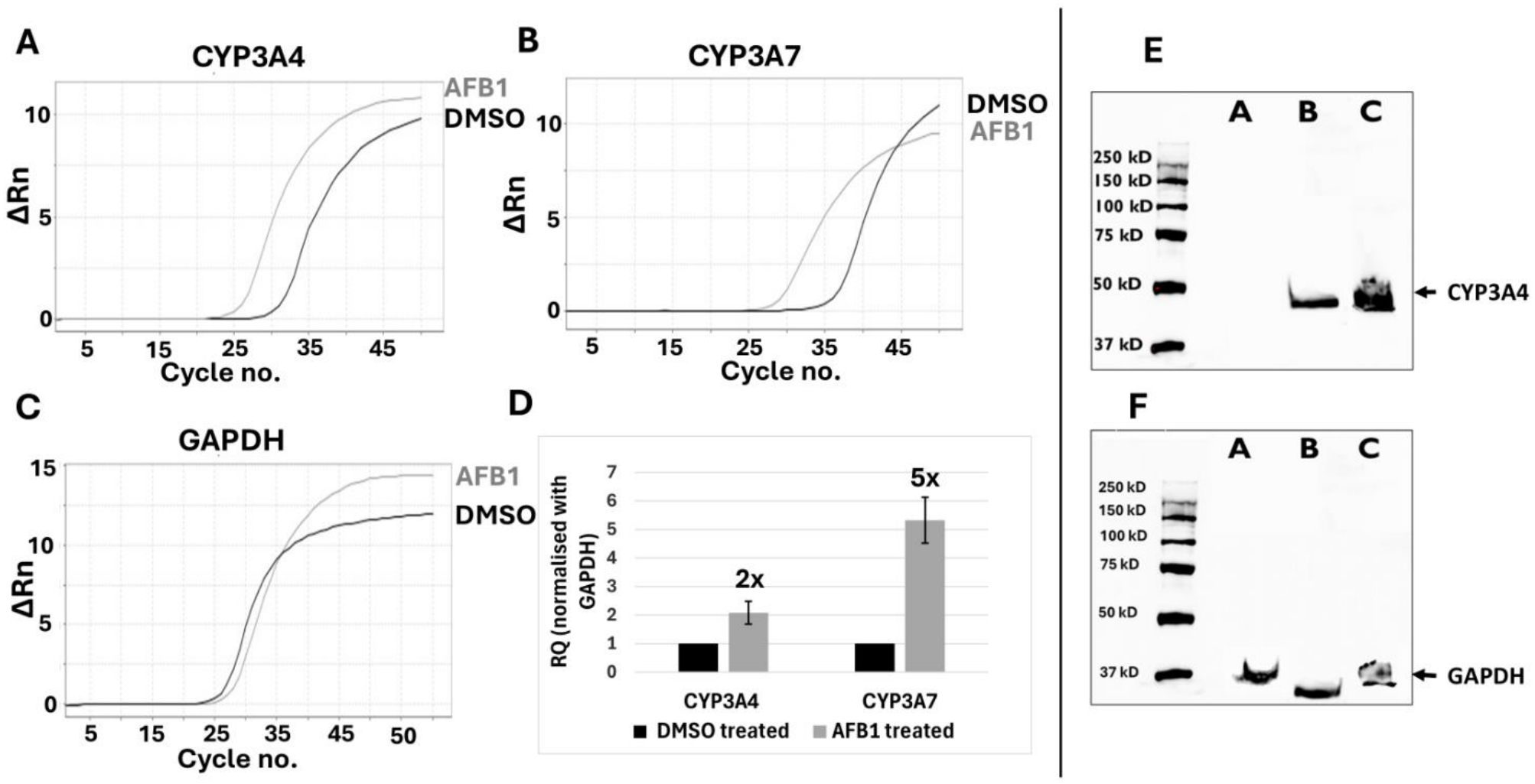
Effect of AFB_1_ on CYP3A4 and CYP3A7 expression in VERO cells. (A to C) qRT-PCR amplification plots showing expression of **CYP3A4**, **CYP3A7**, and **GAPDH** in DMSO-treated (black) and AFB_1_-treated (gray) cells, where Rn is the magnitude of the normalized and baseline corrected fluorescence signal. (D) Relative quantification (RQ) of **CYP3A4** and **CYP3A7** mRNA levels normalized to **GAPDH**, showing a 2-fold and 5-fold increase, respectively, upon AFB_1_ treatment. (E, F) Western blot analysis of CYP3A4 and GAPDH protein expression. Lanes: **A**, Yeast control (YB427); **B**, VERO E6; **C**, YB437 expressing CYP3A4. Data represent mean ± SEM (n = 3, biological replicates).

### Genome wide CRISPR to identify key sensitivity and resistance factors

We conducted a genome wide CRISPR knockout screen using a custom *C.sabaeu*s library (Vervet library) to identify genes that confer AFB_1_ resistance and sensitivity after 7 d (t_7_) and 14 d (t_14_) of exposure to AFB_1_. We conducted a two-step process to identify and rank candidate genes encoding gene products which play a role in modulating sensitivity or resistance to AFB_1_ (**Table 1**). First, we identified candidate genes which were depleted or enriched by comparing the abundance of each sgRNA and corresponding targeted gene in the presence of AFB_1_ at t_7_ and t_14_ compared to t_0_ starting set. We then identified the set of sgRNA/genes that were enriched in the DMSO treatment at t_7_ and t_14_ as compared to t_0_. From the top ranking 100 genes in each category, we excluded candidate genes with sgRNAs with contradictory results (see Tables 1 and 2); a full listing of all genes is presented in Supplementary Table 3. To identify specific enrichment related to AFB_1_ exposure, we compared the set of genes enriched in AFB_1_ to the set enriched in DMSO treatment alone. This approach considers any intrinsic growth advantage or deficiency resulting from targeting a specific gene product. Thus, we define gene products that confer sensitivity as those that show increased cellular survival/proliferation when exposed to AFB_1_ when disrupted as compared to the other mutants, but not when exposed to DMSO for a similar period of time. Similarly, gene products that confer resistance are defined as those which show decreased survival/proliferation when exposed to AFB_1_ when disrupted, as compared to the other mutants, but do not show a similar decreased proliferation/survival when exposed to DMSO for the same period of time (**Table 1 and Table 2**). Genes that were identified under multiple treatments and exposure times were also identified and are shown in a Venn diagram (Supplementary Figure 2) and listed in Supplementary Table 4.

**Table 1:** Genes that confer sensitivity after 7 d and 14 d.

| **Gene<sup>a</sup>** | **Gene Function** | **p-value<sup>b</sup>** | **LFC<sup>c</sup>** |
|---|---|---|---|
| **7 d** |  |  |  |
| **TP53** | p53 is a tumor suppressor that regulates the cell cycle and induces apoptosis | 2.55E-07 | 6.4658 |
| **PCGF1\*** | Polycomb group ring finger 1. | 5.10E-07 | 5.5764 |
| **POR\*** | NADPH-cytochrome P450 reductase transfers electrons from NADP to cytochrome P450. | 5.35E-06 | 5.8272 |
| **SLC36A2\*** | Solute carrier family 36 member 2. | 2.37E-05 | 5.4207 |
| BACH1**\*** | BTB domain and CNC homolog 1. | 2.83E-05 | 5.2761 |
| **DYNC1LI1\*** | Dynein light intermediate chain helps link dynein to cargo for retrograde transport along microtubules. | 3.49E-05 | 4.317 |
| **NF2** | Neurofibromin 2. | 3.95E-05 | 4.3611 |
| **CDKN1A\*** | Cyclin dependent kinase inhibitor 1A. | 4.51E-05 | 3.6888 |
| **multiKO CYP3A4\*** | Cytochrome P450 family 3 subfamily A member 4; Belongs to the cytochrome P450 family. | 0.0015358 | 6.5483 |
| **CCK\*** | Cholecystokinin. | 5.38E-05 | 4.301 |
| **SMARCD1\*** | SWI/SNF related, matrix associated, acting dependent regulator of chromatin, subfamily d, member 1. | 6.60E-05 | 5.4568 |
| APIP**\*** | This enzyme aids methionine salvage and may suppress cell death and inflammation | 0.00018129 | 4.3667 |
| SMARCA4**\*** | controls gene expression by remodeling chromatin and acts as a tumor suppressor. | 0.0003098 | 4.6509 |
| **multiKO_CYP3A7-2\*** | Variant of fetal liver enzyme CYP3A7. | 0.03276 | 4.2898 |
| **SFI1\*** | SFI1 centrin binding protein. | 0.00031184 | 0.47637 |
| **FAM174A** | Family with sequence similarity 174 member A. | 0.00032255 | 3.5292 |
| **TGM6\*** | Transglutaminase 6. | 0.00043577 | 4.795 |
| **ROBO4\*** | Roundabout guidance receptor 4. | 0.00044852 | 4.4773 |
| MXI1**\*** | tumor suppressor that inhibits MYC to control cell growth. | 0.00052042 | 0.55106 |
| **FAM71F2\*** | Family with sequence similarity 71 member F2. | 0.00053215 | 4.2534 |
| **NPAS4\*** | Neuronal PAS domain protein 4. | 0.00054592 | 3.3208 |
| APOA1BP**\*** | This epimerase enables repair of damaged NAD(P)H by converting its S- and R-forms. | 0.00064128 | 3.8537 |
| **ENSCSAP00000011558\*** | Uncharacterized protein | 0.00051022 | 5.2003 |
| **SCCPDH\*** | Saccharopine dehydrogenase (putative). | 0.00073155 | 3.3285 |
| **UCMA\*** | Upper zone of growth plate and cartilage matrix associated. | 0.00076214 | 3.6737 |
| **CDK20\*** | Cyclin dependent kinase 20; Belongs to the protein kinase superfamily. | 0.00084731 | 4.0467 |
| **MUC5AC\*** | Uncharacterized protein | 0.00085598 | 4.0623 |
| KIRREL | (Kin of IRRE-like protein) is involved in cell–cell adhesion | 0.00086618 | 3.7948 |
| RHOF**\*** | GTPase that regulates actin cytoskeleton dynamics | 0.00087791 | 2.957 |
| **HEBP1\*** | Heme binding protein 1. | 0.00089882 | 2.2821 |
| **ZNF292\*** | Zinc finger protein 292. | 0.0009034 | 4.5867 |
| **LUC7L\*** | LUC7 like. | 0.000934 | 3.5317 |
| C12orf5**\*** | TP53-Induced Glycolysis and Apoptosis Regulator | 0.00099214 | 3.1826 |
| **TATDN3\*** | TatD DNase domain containing 3. | 0.0010717 | 4.2107 |
| **C1orf198\*** | Chromosome 1 open reading frame 198. | 0.0010748 | 2.6732 |
| KHDC1**\*** | (KH Domain Containing 1) is involved in RNA binding and regulation | 0.069301 | 2.7032 |
| **CIDEA\*** | Cell death inducing DFFA like effector a. | 0.0011319 | 4.2685 |
| ELL2**\*** | transcription elongation factor | 0.0011676 | 3.7861 |
| **MAGEB6\*** | MAGE family member B6. | 0.0013404 | 3.4617 |
| **ENSCSAP00000018876\*** | Uncharacterized protein. | 0.15338 | 1.6132 |
| **GPR61\*** | G protein-coupled receptor 61; Belongs to the G-protein coupled receptor 1 family. | 0.0015031 | 3.1375 |
| RNF122**\*** | encodes E3 ubiquitin ligase | 0.0015133 | 3.3608 |
| DHX35**\*** | DEAH-box helicase 35. | 0.0015516 | 4.3294 |
| FAM120AOS**\*** | non-coding RNA gene | 0.0015689 | 3.6895 |
| **OR52A5\*** | Olfactory receptor. | 0.0016036 | 2.9034 |
| **ADCK2\*** | AarF domain containing kinase 2. | 0.001674 | 1.7387 |
| **SETD4\*** | SET domain containing 4. | 0.0017443 | 3.6071 |
| ENSCSAP00000017371**\*** | Uncharacterized protein. | 0.0018193 | 2.4546 |
| APLNR**\*** | Apelin Receptor, G protein-coupled receptor | 0.0018321 | 2.6541 |
| **RAB3A\*** | member of the RAB family of small GTPases, regulates vesicle trafficking | 0.0020345 | 3.1601 |
| DMRTB1**\*** | DMRT like family B with proline rich C-terminal 1. | 0.0020707 | 0.91568 |
| LRRC30**\*** | Leucine rich repeat containing 30. | 0.0021763 | 2.7414 |
| **SMARCA5\*** | SWI/SNF related, matrix associated, actin dependent regulator of chromatin, subfamily a, member 5. | 0.0022706 | 0.41838 |
| SEMA3B**\*** | secreted semaphorin involved in axon guidance | 0.0022813 | 2.9623 |
| C5orf28**\*** | Poorly characterized | 0.0023216 | 4.5498 |
| ADRB3**\*** | Beta-3 Adrenergic Receptor | 0.0023384 | 3.6558 |
| **TDRD7\*** | Tudor domain containing 7. | 0.0023752 | 3.8767 |
| C12orf75**\*** | Poorly characterized | 0.002393 | 3.2575 |
| ZNF804A**\*** | Zinc Finger Protein 804A | 0.002394 | 3.7985 |
| CCDC124**\*** | Coiled-Coil Domain Containing 124, Involved in cytokinesis | 0.0024583 | 1.7633 |
| **CYS1\*** | Cystin 1. | 0.0025317 | 3.9237 |
| C6orf120**\*** | inflammatory responses | 0.0025593 | 3.1314 |
| MTF1**\*** | Metal Regulatory Transcription Factor 1; crucial for metal homeostasis and cellular stress responses. | 0.0025919 | 3.1659 |
| KCNA3**\*** | Potassium Voltage-Gated Channel Subfamily A Member 3; regulating membrane potential in immune and nervous system cells. | 0.02546 | 3.9672 |
| **FAM151A\*** | Family with sequence similarity 151 member A. | 0.0026556 | 2.1016 |
| **GNAI1\*** | G protein subunit alpha i1. | 0.0027235 | 3.1631 |
| **TIFA\*** | TRAF interacting protein with forkhead associated domain. | 0.0027378 | 2.9852 |
| UPK2**\*** | Uroplakin 2; Structural protein in urothelial cells; plays a role in urinary tract barrier function. | 0.0027801 | 3.1078 |
| **TBXAS1\*** | Thromboxane A synthase 1; Belongs to the cytochrome P450 family. | 0.0028081 | 3.6266 |
| MYOD1**\*** | Myogenic Differentiation 1, Master regulator of muscle cell differentiation | 0.0028275 | 4.2633 |
| **POLR3D\*** | RNA polymerase III subunit D. | 0.0028499 | 0.31746 |
| CTGF**\*** | Connective Tissue Growth Factor | 0.0029035 | 3.6524 |
| **STAT4\*** | Signal transducer and activator of transcription. | 0.0029234 | 2.5737 |
| RPS6KA6**\*** | Ribosomal Protein S6 Kinase A6; kinase involved in cell signaling | 0.0029468 | 3.7536 |
| IDS**\*** | Iduronate 2-Sulfatase; Enzyme that breaks down glycosaminoglycans; mutations cause Hunter syndrome (a lysosomal storage disorder). | 0.0029917 | 4.1081 |
| HTRA3**\*** | HtrA Serine Peptidase 3; A serine protease involved in apoptosis regulation | 0.0030187 | 2.5138 |
| **VWA7\*** | Von Willebrand factor A domain containing 7. | 0.0032319 | 0.70939 |
| CDX4**\*** | Caudal Type Homeobox 4; Transcription factor involved in embryonic development, | 0.003287 | 2.3745 |
| DACT3**\*** | Dishevelled Binding Antagonist of Beta Catenin 3 | 0.003337 | 4.2304 |
| PRKD1**\*** | Protein Kinase D1; Involved in signal transduction, cell proliferation, apoptosis | 0.003353 | 3.4067 |
| **PABPC1L\*** | Polyadenylate-binding protein; Binds the poly(A) tail of mRNA. Belongs to the polyadenylate-binding protein type-1 family. | 0.0034257 | 1.1109 |
| SERINC5**\*** | Serine incorporator 5. | 0.0034777 | 2.4974 |
| ARHGAP10**\*** | regulate actin cytoskeleton dynamics and cell migration. | 0.0035557 | 2.7581 |
| GAREM**\*** | Involved in cell migration and adhesion, particularly in epithelial cells. | 0.0036072 | 3.0773 |
| B4GALT4**\*** | Polypeptide N-acetylgalactosaminyltransferase. | 0.0037725 | 3.5283 |
| TMEM88**\*** | Wnt signaling and regulates cell growth and differentiation | 0.0037929 | 2.4147 |
| CMTM2**\*** | cell cycle regulation and immune response | 0.0038066 | 2.8751 |
| HDAC6**\*** | histone deacetylase that regulates microtubule dynamics | 0.0038882 | 0.85877 |
| SUMO1**\*** | Small ubiquitin-related modifier; Small ubiquitin-like modifier 1 | 0.00062139 | 4.4608 |
| **PLPPR1\*** | Phospholipid phosphatase related 1. | 0.0040269 | 2.7145 |
| WFDC2**\*** | inhibition of proteases | 0.0040397 | 2.4432 |
| VGLL4**\*** | transcriptional co-regulator involved in muscle development and tissue regeneration. | 0.0040407 | 2.8065 |
| ENSCSAP00000017718**\*** | Uncharacterized protein. | 0.00086567 | 4.1096 |
| CLRN3**\*** | Implicated in sensory cell function, particularly in the inner ear, related to Usher syndrome | 0.004181 | 0.71589 |
| ENSCSAP00000010424 | Uncharacterized protein. | 0.0042391 | 2.2751 |
| **14 d** |  |  |  |
| **TP53** | p53 is a tumor suppressor that controls cell cycle and induces apoptosis. | 2.55E-07 | 8.9917 |
| **PCGF1\*** | Polycomb group ring finger 1. | 1.78E-06 | 8.2586 |
| **POR\*** | NADPH-cytochrome P450 reductase transfers electrons from NADP to cytochrome P450 | 1.05E-05 | 8.0304 |
| **ZNF292\*** | Zinc finger protein 292. | 2.17E-05 | 7.6402 |
| **NPAS4\*** | Neuronal PAS domain protein 4. | 3.39E-05 | 5.56 |
| **SMARCD1\*** | SWI/SNF related, matrix associated, actin dependent regulator of chromatin, subfamily d, member 1. | 4.31E-05 | 8.0258 |
| **multiKO_CYP3A4\*** | Cytochrome P450 family 3 subfamily A member 4; Belongs to the cytochrome P450 family. | 0.0017178 | 8.9218 |
| **NF2** | Neurofibromin 2. | 8.13E-05 | 6.8384 |
| **SLC36A2\*** | Solute carrier family 36-member 2 | 8.64E-05 | 7.3408 |
| BACH1**\*** | BTB domain and CNC homolog 1. | 0.00017874 | 7.1327 |
| LRRC30**\*** | Leucine rich repeat containing 30. | 0.00019047 | 5.3466 |
| **FAM71F2\*** | Family with sequence similarity 71 member F2. | 0.00023382 | 5.7115 |
| **TGM6\*** | Transglutaminase 6 | 0.00026289 | 7.2978 |
| **CYS1\*** | Cystin 1 | 0.0002736 | 6.513 |
| **HEBP1\*** | Heme binding protein 1. | 0.00031184 | 3.2375 |
| **SFI1\*** | SFI1 centrin binding protein | 0.00052042 | 1.0504 |
| **CDKN1A\*** | Cyclin dependent kinase inhibitor 1A. | 0.00054133 | 4.5108 |
| **CCK\*** | Cholecystokinin. | 0.00059819 | 5.7509 |
| **UCMA\*** | Upper zone of growth plate and cartilage matrix associated. | 0.00060609 | 4.7989 |
| **FAM174A** | Family with sequence similarity 174 member A. | 0.00064536 | 4.6668 |
| **CDK20\*** | Cyclin dependent kinase 20; Belongs to the protein kinase superfamily. | 0.00078815 | 6.0111 |
| NCBP2L**\*** | This protein is part of the cap-binding complex that regulates mRNA processing and export. | 0.00080192 | 5.45 |
| ALDH16A1**\*** | Aldehyde dehydrogenase family 16 member A1 | 0.00082283 | 4.0724 |
| **CIDEA\*** | Cell death inducing DFFA like effector a | 0.00082385 | 6.0277 |
| **ADCK2\*** | AarF domain containing kinase 2. | 0.00089882 | 2.6466 |
| **MUC5AC\*** | Uncharacterized protein. | 0.0009187 | 6.2116 |
| DHX35**\*** | DEAH-box helicase 35. | 0.0010314 | 5.9926 |
| NR1D2**\*** | Nuclear receptor subfamily 1 group D member 2. | 0.0010518 | 5.0179 |
| **TIFA\*** | TRAF interacting protein with forkhead associated domain. | 0.0010569 | 3.8892 |
| **C1orF198\*** | Chromosome 1 open reading frame 198. | 0.0010967 | 4.2989 |
| APOA1BP | NAD(P)H-hydrate epimerase enables repair of damaged NAD(P)H by converting its S- and R-epimers | 0.0011064 | 5.3048 |
| **DYNC1LI1\*** | Dynein light intermediate chain links dynein to cargo for retrograde transport along microtubule. | 0.001164 | 5.4371 |
| SLC6A19**\*** | Transporter; Belongs to the sodium: neurotransmitter symporter (SNF) (TC 2.A.22) family. | 0.0011839 | 5.7772 |
| CYB5A**\*** | Cytochrome b5 type A; Belongs to the cytochrome b5 family. | 0.0011956 | 6.8302 |
| **ENSCSAP00000018876\*** | Uncharacterized protein. | 0.1505 | 3.5978 |
| **CYP3A7-2\*** | Uncharacterized protein. | 0.051347 | 5.6151 |
| GCNT7**\*** | Glucosaminyl (N-acetyl) transferase family member 7. | 0.0012966 | 6.6681 |
| SMARCA4**\*** | protein involved in chromatin remodeling | 0.0013874 | 5.8824 |
| **ENSCSAP00000011558\*** | Uncharacterized protein. | 0.0011589 | 7.0364 |
| HELZ2**\*** | Helicase with zinc finger 2. | 0.0015031 | 6.19 |
| OR1A2**\*** | Olfactory receptor family 1 subfamily A member 2. | 0.0015674 | 3.4997 |
| **TBXAS1\*** | Thromboxane A synthase 1; Belongs to the cytochrome P450 family. | 0.0016592 | 5.3828 |
| **SCCPDH\*** | Saccharopine dehydrogenase (putative). | 0.001674 | 4.5537 |
| C19orf48**\*** | Chromosome 19 open reading frame 48. | 0.0018698 | 6.3103 |
| **VWA7\*** | Von Willebrand factor A domain containing 7. | 0.0018759 | 0.94344 |
| WDR87**\*** | WD repeat domain 87. | 0.0018973 | 4.535 |
| **SETD4\*** | SET domain containing 4. | 0.0019075 | 5.3841 |
| **LUC7L\*** | LUC7 like. | 0.0019896 | 4.9797 |
| PTPN3**\*** | Tyrosine-protein phosphatase non-receptor type; May act at junctions between the membrane and the cytoskeleton | 0.0020021 | 4.6466 |
| **RAB3A\*** | RAB3A, member RAS oncogene family. | 0.0020697 | 4.8196 |
| **PABPC1L\*** | Polyadenylate-binding protein; Binds the poly(A) tail of mRNA. Belongs to the polyadenylate-binding protein type-1 family. | 0.0020707 | 2.286 |
| SPG21**\*** | SPG21 abhydrolase domain containing maspardin. | 0.0020733 | 6.4373 |
| FUOM**\*** | Fucose mutarotase. | 0.0021533 | 3.7656 |
| SUMO1**\*** | Small ubiquitin-related modifier. | 0.0021589 | 5.7884 |
| ENSCSAP00000000265**\*** | Uncharacterized protein. | 0.060766 | 4.817 |
| KLHDC7A**\*** | Kelch domain containing 7A. | 0.0022278 | 5.0854 |
| RC3H2**\*** | Ring finger and CCCH-type domains 2 | 0.0024155 | 4.1316 |
| **OR52A5\*** | Olfactory receptor. | 0.0024297 | 4.0112 |
| APIP**\*** | Methylthioribulose-1-phosphate dehydratase is involved in methionine salvage. | 0.0024868 | 5.4303 |
| RNF152**\*** | Ring finger protein 152. | 0.0025027 | 3.6717 |
| ENSCSAP00000018664**\*** | Ig-like domain-containing protein. | 0.01205 | 4.2036 |
| **PLPPR1\*** | Phospholipid phosphatase related 1. | 0.0026184 | 5.0939 |
| SERINC5**\*** | Serine incorporator 5 | 0.0026551 | 4.0264 |
| **GNAI1\*** | G protein subunit alpha i1. | 0.0026633 | 3.5945 |
| HOXD13**\*** | Homeobox D13. | 0.0027388 | 4.8553 |
| TMC1**\*** | Transmembrane channel-like protein. | 0.0027413 | 5.5763 |
| KBTBD13**\*** | Kelch repeat and BTB domain containing 13. | 0.002752 | 4.0635 |
| **TDRD7\*** | Tudor domain containing 7. | 0.0027709 | 5.3557 |
| DPF3**\*** | Double PHD fingers 3. | 0.0028163 | 5.461 |
| **POLR3D\*** | RNA polymerase III subunit D. | 0.0028499 | 0.34331 |
| **TATDN3\*** | TatD DNase domain containing 3. | 0.0029387 | 5.4634 |
| **SMARCA5\*** | SWI/SNF related, matrix associated, actin dependent regulator of chromatin, subfamily a, member 5. | 0.0030356 | 0.085124 |
| CDCP1**\*** | CUB domain containing protein 1. | 0.0030743 | 4.9537 |
| KHDC1**\*** | RNA-binding protein likely involved in RNA regulation, with expression in brain and testis | 0.044114 | 4.3228 |
| IKZF1**\*** | IKAROS family zinc finger 1. | 0.0031172 | 5.2704 |
| C2orf88**\*** | Chromosome 2 open reading frame 88. | 0.0031845 | 3.7432 |
| DMRTB1**\*** | DMRT like family B with proline rich C-terminal 1. | 0.0032319 | 1.1879 |
| **FAM151A\*** | Family with sequence similarity 151 member A. | 0.0032533 | 5.519 |
| **GPR61\*** | G protein-coupled receptor 61; Belongs to the G-protein coupled receptor 1 family. | 0.0032987 | 4.5243 |
| TSN**\*** | Translin. | 0.0033446 | 4.0663 |
| PLEKHA1**\*** | Pleckstrin homology domain containing A1. | 0.0034257 | 3.214 |
| **MAGEB6\*** | MAGE family member B6. | 0.0034441 | 4.7901 |
| ENSCSAP00000000550**\* or LOC103247984** | Uncharacterized protein | 0.0034502 | 6.2715 |
| COCH**\*** | Cochlin | 0.003542 | 6.5881 |
| FAM126A**\*** | Family with sequence similarity 126 member A | 0.0035491 | 3.4489 |
| RTP4**\*** | Receptor transporter protein 4 | 0.0035496 | 4.5621 |
| IQCD**\*** | IQ motif containing D | 0.0036032 | 0.64945 |
| PLSCR1**\*** | Phospholipid scramblase mediates bidirectional phospholipid movement across membranes, disrupting lipid asymmetry. | 0.015516 | 3.3846 |
| APC2**\*** | APC regulator of WNT signaling pathway 2. | 0.0038194 | 5.4482 |
| GALNT2**\*** | Polypeptide N-acetylgalactosaminyltransferase | 0.0038882 | 4.6323 |
| COL24A1**\*** | Collagen type XXIV alpha 1 chain. | 0.0039545 | 4.1136 |
| CRADD**\*** | Death domain-containing protein | 0.0040035 | 2.8544 |
| GPR6**\*** | G protein-coupled receptor 6; Belongs to the G-protein coupled receptor 1 family | 0.0040524 | 5.7419 |
| **STAT4\*** | Signal transducer and activator of transcription | 0.0040728 | 3.7723 |
| **ROBO4\*** | Roundabout guidance receptor 4 | 0.0040892 | 5.4139 |
| HIST1H2AA**\* or H2AC1** | H2AC1 - Histone H2A; Belongs to the histone H2A family | 0.0042065 | 3.898 |

**<sup>a</sup>**The gene list excluded PARP 11, NR2F1, ILI8RAP, STAT3 genes from 7 d and PARP 11, SLC23A3, STAT3, NR2F1 genes from 14 d, as LFC calculations were contradictory for different sgRNAs.
**<sup>b</sup>p-value** indicates the statistical significance of the observed change (smaller values mean stronger evidence).
**<sup>c.</sup>LFC (log<sub>2</sub> fold change)** indicates the magnitude and of gene expression change.
**\***Represents genes which are significant in AFB1-treated samples but not in untreated control.
**Bold** indicates genes appearing at both 7 d and 14 d.

**Table 2:** Genes that confer resistance after 7 d and 14 d.

| **Gene<sup>a</sup>** | **Gene Function** | **p-value<sup>b</sup>** | **LFC<sup>c</sup>** |
|---|---|---|---|
| **7 d** |  |  |  |
| **MRPL17** | Mitochondrial ribosomal protein L17; Belongs to the bacterial ribosomal protein bL17 family. | 0.99994 | -3.1632 |
| **MRPL41** | Mitochondrial ribosomal protein L41 | 0.762 | -2.5281 |
| **CRCP** | CGRP receptor component | 0.98101 | -3.4702 |
| UBA3 | Ubiquitin like modifier activating enzyme 3 | 0.46214 | -2.1215 |
| **GADD45GIP1** | GADD45G interacting protein 1 | 0.91055 | -2.1476 |
| **C14orf80\*** | , now officially known as TEDC1 (Tubulin Epsilon and Delta Complex 1), encodes a centrosomal protein primarily involved in organizing the cell's structural skeleton | 0.99998 | -2.4881 |
| GTF2H5**\*** | General transcription factor IIH subunit 5. | 0.98307 | -2.2156 |
| MCM5 | DNA helicase; Belongs to the MCM family. | 0.99998 | -5.0196 |
| **ARFRP1** | ADP ribosylation factor related protein 1 | 0.58121 | -2.2371 |
| ENSCSAG00000007325**\*** or FDX1L**\*** | 2Fe-2S ferredoxin-type domain-containing protein. | 0.98036 | -3.5441 |
| **GEMIN5** | Gem nuclear organelle associated protein 5 | 0.56954 | -1.7112 |
| NDUFAB1 | Acyl carrier protein; Carrier of the growing fatty acid chain in fatty acid biosynthesis. | 0.99995 | -3.8434 |
| PISD | Catalyzes phosphatidylethanolamine synthesis; key in mitochondrial phospholipid metabolism | 0.99979 | -2.4382 |
| PCOLCE2**\*** | Procollagen C-endopeptidase enhancer 2. | 0.5487 | -0.48994 |
| ATXN7L3**\*** | Involved in histone modification and gene activation via the SAGA complex. | 0.99875 | -2.9442 |
| **MIS18A** | MIS18 kinetochore protein A | 0.99994 | -2.7405 |
| **INTS3\*** | Integrator complex subunit 3. | 0.8339 | -2.0402 |
| CLP1 | encodes an RNA kinase enzyme,plays a critical role in cellular RNA processing. | 0.99993 | -3.4642 |
| ISCA2 | Iron-sulfur cluster assembly 2. | 0.99294 | -1.8255 |
| NMT1**\*** | Glycylpeptide N-tetradecanoyltransferase; Adds a myristoyl group to the N-terminal glycine residue of certain cellular proteins; Belongs to the NMT family. | 0.9901 | -2.8433 |
| ATP6V0D1**\*** | Subunit of V-ATPase, helps acidify compartments for cellular transport. | 0.99993 | -3.5998 |
| **MRPS9\*** | Mitochondrial ribosomal protein S9; Belongs to the universal ribosomal protein uS9 family. | 0.99626 | -3.3385 |
| **TELO2** | Telomere maintenance 2 | 0.93464 | -1.737 |
| ENSCSAG00000015165**\***<br>Or EFTUD1**\*** | encodes an enzyme essential for cellular protein production | 0.99991 | -4.1642 |
| **MCM3\*** | DNA helicase; Belongs to the MCM family. | 0.7706 | -3.1741 |
| PGRMC2**\*** | Progesterone receptor membrane component 2; Belongs to the cytochrome b5 family. | 0.82979 | -1.9709 |
| ENSCSAG00000018952**\*** | Ribosomal protein; Belongs to the universal ribosomal protein uL1 family. | 0.99987 | -3.4384 |
| **ENSCSAP00000003947** | Protein Mis18-beta | 0.97014 | -1.3997 |
| **ENSCSAP00000018454\*** | Ribosomal_L7Ae domain-containing protein. | 0.99985 | -4.4152 |
| ELMSAN1**\*** | ELM2 and Myb/SANT domain containing 1. | 0.99986 | -3.7495 |
| TBC1D20**\*** | TBC1 domain family member 20 | 0.87785 | -1.6769 |
| LILRA4**\*** | Leukocyte immunoglobulin like receptor A4 | 0.70587 | -0.042883 |
| RRP12**\*** | Ribosomal RNA processing 12 homolog | 0.83429 | -3.0303 |
| ENSCSAG00000013178<br>Or SNRNP25 | Ubiquitin-like domain-containing protein. | 0.82792 | -3.1281 |
| **MRPS24\*** | Mitochondrial ribosomal protein S24. | 0.99935 | -2.0451 |
| MRPL36**\*** | Ribosomal protein; Belongs to the bacterial ribosomal protein bL36 family. | 0.99979 | -3.4267 |
| **ENSCSAP00000008052\*** | Phosphoglycerate kinase | 0.0017661 | -2.9618 |
| **WARS2\*** | Tryptophanyl tRNA synthetase 2, mitochondrial; Belongs to the class-I aminoacyl-tRNA synthetase family. | 0.99977 | -1.8167 |
| PPP1CB**\*** | Serine/threonine-protein phosphatase; Belongs to the PPP phosphatase family. | 0.99976 | -2.9568 |
| NAE1**\*** | Activates NEDD8 for protein neddylation, regulating protein degradation pathways. | 0.96205 | -4.082 |
| ENSCSAG00000006124<br>Or CDIPT**\*** | Uncharacterized protein; | 0.9974 | -3.846 |
| NKAIN1**\*** | Annotation not available | 0.8046 | -1.3349 |
| **CAMLG** | Calcium signal-modulating cyclophilin ligand; Likely involved in the mobilization of calcium because of the TCR/CD3 complex interaction. Binds to cyclophilin B | 0.9455 | -1.4359 |
| PNPLA1**\*** | Patatin like phospholipase domain containing 1. | 0.72074 | -1.2516 |
| AR**\*** | Androgen receptor. | 0.91624 | -1.2358 |
| ENSCSAG00000008170**\***<br>Or SHISA9**\*** | Uncharacterized protein. | 0.48734 | -2.396 |
| UCHL5 | Ubiquitin carboxyl-terminal hydrolase. | 0.9859 | -2.0451 |
| GET3**\*** / ASNA1**\*** | ATPase ASNA1 aids in inserting tail-anchored proteins into the ER | 0.17048 | -3.1795 |
| STRC**\*** | Stereocilin | 0.51275 | -2.4265 |
| HYOU1 | Hypoxia up-regulated 1. | 0.99967 | -4.0569 |
| ANKRD49**\*** | Ankyrin repeat domain 49. | 0.95782 | -1.5449 |
| COASY**\*** | Coenzyme A synthase | 0.96275 | -3.5102 |
| MARS2**\*** | Methionyl-tRNA synthetase 2, mitochondrial; Belongs to the class-I aminoacyl-tRNA synthetase family. | 0.99966 | -2.0672 |
| **NAA10\*** | N(alpha)-acetyltransferase 10, NatA catalytic subunit. | 0.99965 | -2.6973 |
| DAD1**\*** | DAD1 initiates N-glycosylation by transferring glycan to nascent proteins. | 0.99964 | -3.0962 |
| **CD3EAP\*** | CD3e molecule associated protein. | 0.96574 | -3.0911 |
| **MRPL34\*** | Mitochondrial ribosomal protein L34 | 0.99964 | -2.3698 |
| **GET1 /WRB** | Guided entry of tail-anchored proteins factor 1 | 0.99121 | -3.7099 |
| **ATP6V0Bv** | subunit of the vacuolar ATPase (V-ATPase) complex | 0.89756 | -2.5755 |
| PTX3**\*** | Pentraxin 3. | 0.99962 | -1.8774 |
| **RFC5\*** | Replication factor C subunit 5. | 0.9996 | -2.3958 |
| **ENSCSAP00000018243\*** | Uncharacterized protein | 0.0015113 | -1.1611 |
| **RPP21** | Ribonuclease P/MRP subunit p21. | 0.85112 | -1.1514 |
| EVX2**\*** | Even-skipped homeobox 2. | 0.95694 | -1.4128 |
| TRIP6**\*** | Thyroid hormone receptor interactor 6. | 0.87504 | -2.5132 |
| FIS1**\*** | Mitochondrial fission 1 protein; Involved in the fragmentation of the mitochondrial network and its perinuclear clustering | 0.61968 | -0.97983 |
| URB2**\*** | URB2 ribosome biogenesis homolog. | 0.99949 | -3.2487 |
| **HJURP** | Holliday junction recognition protein | 0.99947 | -3.6166 |
| **APLF\*** | Aprataxin and PNKP like factor | 0.86892 | -1.7185 |
| **TRMT112\*** | Uncharacterized protein | 0.87616 | -0.32208 |
| EIF3K**\*** | Helps initiate protein synthesis and recycle ribosomes. | 0.99946 | -2.5422 |
| UTP15**\*** | UTP15 small subunit processome component. | 0.87857 | -1.6791 |
| **ENSCSAP00000018492** | annotation not available | 0.99666 | -1.0901 |
| PRKCD**\*** | Regulates cell death and survival, involved in apoptosis and tumor suppression. | 0.99944 | -2.2121 |
| **MRPL57** | Mitochondrial ribosomal protein L57. | 0.74955 | -1.1559 |
| **DOHH\*** | Deoxyhypusine hydroxylase converts deoxyhypusine to hypusine, a key modification in eIF-5A. | 0.16393 | -2.1723 |
| GEMIN4**\*** | Gem nuclear organelle associated protein 4. | 0.99942 | -2.454 |
| TRABD**\*** | TraB domain containing | 0.73628 | -2.5471 |
| SRP14**\*** | Uncharacterized protein | 0.68812 | -0.31758 |
| EPYC**\*** | Epiphycan. | 0.070949 | -0.55083 |
| ENSCSAP00000010156**\*** | Ig-like domain-containing protein. | 0.95015 | -0.23132 |
| EMP1**\*** | Epithelial membrane protein 1. | 0.99936 | -2.385 |
| MED11**\*** | Mediator subunit 1 helps activate gene transcription | 0.89859 | -1.6844 |
| MEF2B**\*** | Myocyte enhancer factor 2B | 0.51798 | -2.9977 |
| CLDND2**\*** | Claudin domain containing 2. | 0.99933 | -2.2149 |
| ENSCSAG00000010080**\*** | Uncharacterized protein | 0.99932 | -2.3137 |
| ZNHIT2 | Zinc finger HIT-type containing 2. | 0.99932 | -5.6826 |
| CNEP1R1**\*** | CTD nuclear envelope phosphatase 1 regulatory subunit 1. | 0.93315 | -2.3098 |
| ENSCSAP00000005377**\*** | Ig-like domain-containing protein. | 0.93861 | -1.1751 |
| ENSCSAG00000011613**\***<br>Or RSL24D1**\*** | Ribosomal L24 domain containing 1. | 0.992 | -1.9984 |
| THADA**\*** | THADA armadillo repeat containing | 0.62783 | -2.2827 |
| TFB2M**\*** | rRNA adenine N(6)-methyltransferase; Belongs to the class I-like SAM-binding methyltransferase superfamily. rRNA adenine N(6)-methyltransferase family. | 0.98584 | -4.0043 |
| ZNF593**\*** | Zinc finger protein 593. | 0.6221 | -0.7454 |
| PSMG4**\*** | Proteasome assembly chaperone 4 | 0.99924 | -2.2914 |
| IL4I1**\*** | Amine oxidase. | 0.99922 | -2.0901 |
| FBXW7**\*** | F-box and WD repeat domain containing 7 | 0.78563 | -2.6557 |
| UQCRFS1**\*** | Cytochrome b-c1 complex subunit Rieske | 0.9992 | -1.4176 |
| **14 d** |  |  |  |
| MRPS30 | Mitochondrial ribosomal protein S30. | 0.99164 | -2.0099 |
| **MRPL17** | Mitochondrial ribosomal protein L17; Belongs to the bacterial ribosomal protein bL17 family. | 0.99999 | -2.8042 |
| **ENSCSAP00000003947** | Protein Mis18-beta | 0.99993 | -1.8028 |
| **GADD45GIP1** | ADD45G interacting protein 1. | 0.99949 | -2.3606 |
| **RPP21** | Ribonuclease P/MRP subunit p21 | 0.97011 | -1.5041 |
| **ARFRP1\*** | ADP ribosylation factor related protein 1 | 0.45053 | -1.098 |
| **MIS18A** | MIS18 kinetochore protein A. | 0.99999 | -2.1808 |
| BCL2L10**\*** OR<br>ENSCSAG00000011373**\*** | Uncharacterized protein | 0.71182 | -0.63611 |
| **WRB / GET1** | Guided entry of tail-anchored proteins factor 1 | 0.93048 | -3.0461 |
| TRNAU1AP**\*** | tRNA selenocysteine 1 associated protein 1 | 0.99998 | -1.6831 |
| RNF168**\*** | E3 ubiquitin ligase involved in the DNA damage response. | 0.62936 | -0.89604 |
| **ATP6V0B\*** | subunit of the vacuolar ATPase (V-ATPase) complex | 0.81937 | -1.9171 |
| FEN1**\*** | Flap endonuclease 1 cleaves 5'-flap structures during DNA replication and repair. | 0.62692 | -0.46574 |
| **MRPL57** | Mitochondrial ribosomal protein L57 | 0.9996 | -1.6739 |
| DDX54**\*** | ATP-dependent RNA helicase DDX54; Belongs to the DEAD box helicase family. DDX54/DBP10 subfamily. | 0.99997 | -2.3457 |
| ENSCSAP00000018809**\*** | Thioredoxin; Belongs to the thioredoxin family | 0.93936 | -0.79604 |
| NELFB**\*** | Negative elongation factor complex member B | 0.98632 | -2.0995 |
| **ENSCSAP00000018492** | annotation not available | 0.73472 | -0.97379 |
| **GEMIN5** | Gem nuclear organelle associated protein 5 | 0.5675 | -1.1534 |
| **MRPL34** | Mitochondrial ribosomal protein L34 | 0.89453 | -2.5935 |
| **TELO2** | Telomere maintenance 2 | 0.99995 | -1.4946 |
| SEBOX**\*** | SEBOX homeobox. | 0.99994 | -1.8149 |
| **C14orf80** | Poorly characterized | 0.99969 | -1.9789 |
| SNF8 | SNF8 is crucial for MVB formation and cargo sorting. | 0.99965 | -2.0858 |
| NDUFB7**\*** | NADH: ubiquinone oxidoreductase subunit B7. | 0.99991 | -1.7277 |
| ACIN1**\*** | Apoptotic chromatin condensation inducer 1 | 0.77796 | -1.3185 |
| NGRN**\*** | Neugrin, neurite outgrowth associated | 0.94856 | -1.6693 |
| PRKDC | Protein kinase, DNA-activated, catalytic subunit; Belongs to the PI3/PI4-kinase family. | 0.99334 | -2.652 |
| **MRPS9\*** | Mitochondrial ribosomal protein S9; Belongs to the universal ribosomal protein uS9 family. | 0.97888 | -1.7525 |
| NPY4R**\*** | G_PROTEIN_RECEP_F1_2 domain-containing protein; Belongs to the G-protein coupled receptor 1 family. | 0.99987 | -1.8584 |
| **CAMLG** | Calcium signal-modulating cyclophilin ligand; Likely involved in the mobilization of calcium as a result of the TCR/CD3 complex interaction. Binds to cyclophilin B | 0.90008 | -1.0563 |
| ENSCSAP00000015429 | Tim44 domain-containing protein. | 0.0006173 | -1.6575 |
| SARS2 | SARS2 - AA_TRNA_LIGASE_II domain-containing protein | 0.95525 | -1.6288 |
| ZIC2**\*** | Zic family member 2 | 0.9998 | -2.3017 |
| SYNGR1**\*** | Synaptogyrin | 0.69141 | -1.3068 |
| **MRPL41** | Mitochondrial ribosomal protein L41 | 0.63726 | -0.84702 |
| **CRCP** | CGRP receptor component | 0.99859 | -2.3826 |
| **MCM3\*** | DNA helicase; Belongs to the MCM family. | 0.99238 | -1.7599 |
| LRRC4B**\*** | Leucine rich repeat containing 4B | 0.99976 | -2.0217 |
| CHCHD4**\*** | Coiled-coil-helix-coiled-coil-helix domain containing 4 | 0.99714 | -2.4526 |
| TTF2**\*** | Uncharacterized protein | 0.65332 | -2.4941 |
| DUSP6**\*** | Dual specificity protein phosphatase; Belongs to the protein-tyrosine phosphatase family. Non- receptor class dual specificity subfamily | 0.99973 | -1.1707 |
| XRCC3 | DNA repair protein | 0.45412 | -2.3238 |
| **WARS2** | Tryptophanyl tRNA synthetase 2, mitochondrial; Belongs to the class-I aminoacyl-tRNA synthetase family. | 0.82599 | -1.4457 |
| NADK**\*** | NAD kinase | 0.77766 | -1.7388 |
| MRPL20**\*** | Uncharacterized protein | 0.049627 | -1.1569 |
| ATP6V1E1**\*** | ATPase H+ transporting V1 subunit E1 | 0.95031 | -1.0688 |
| MRPS14**\*** | Mitochondrial ribosomal protein S14 | 0.74341 | -2.1032 |
| ASB5**\*** | Ankyrin repeat and SOCS box containing 5. | 0.7352 | -1.2182 |
| IGHE**\*** | Immunoglobulin heavy constant epsilon. | 0.9997 | -1.5585 |
| **ENSCSAP00000018243\*** | Uncharacterized protein. | 0.0015113 | -1.1611 |
| C11orf95**\*** | Chromosome 11 open reading frame 95. | 0.95975 | -1.761 |
| **NAA10\*** | N(alpha)-acetyltransferase 10, NatA catalytic subunit | 0.9997 | -2.0291 |
| MRPL42**\*** | Mitochondrial ribosomal protein L42 | 0.97499 | -1.5033 |
| CCT8**\*** | Chaperonin containing TCP1 subunit 8 | 0.99969 | -1.9225 |
| RTFDC1**\*** | Replication termination factor 2 | 0.97972 | -2.1932 |
| **RFC5\*** | Replication factor C subunit 5 | 0.99967 | -1.7567 |
| **DOHH\*** | Deoxyhypusine hydroxylase converts deoxyhypusine to hypusine, a key modification in eIF-5A. | 0.17948 | -1.6848 |
| RPP25L | Ribonuclease P/MRP subunit p25 like. | 0.99964 | -2.2565 |
| C15orf41**\*** | Chromosome 15 open reading frame 41 | 0.99948 | -1.6998 |
| MRPL53**\*** | Mitochondrial ribosomal protein L53 | 0.76018 | -0.96335 |
| TUFM | Elongation factor Tu: This protein promotes the GTP-dependent binding of aminoacyl- tRNA to the A-site of ribosomes during protein biosynthesis. | 0.98292 | -1.635 |
| METTL3**\*** | Methyltransferase like 3; Belongs to the MT-A70-like family. | 0.79728 | -1.3658 |
| **CD3EAP\*** | CD3e molecule associated protein | 0.92271 | -2.4072 |
| **TRMT112\*** | Uncharacterized protein | 0.86169 | -1.4387 |
| COPS8 | A subunit of the COP9 signalosome complex, which regulates protein degradation by controlling E3 ubiquitin ligases. | 0.35699 | -0.94882 |
| **MRPS24** | Mitochondrial ribosomal protein S24 | 0.9212 | -2.4223 |
| **ENSCSAP00000018454\*** | Ribosomal_L7Ae domain-containing protein | 0.38463 | -1.0168 |
| CCT3**\*** | T-complex protein 1 subunit gamma | 0.99954 | -1.7244 |
| **INTS3\*** | Integrator complex subunit 3. | 0.79136 | -1.5201 |
| VARS2 | Valyl-tRNA synthetase 2, mitochondrial; Belongs to the class-I aminoacyl-tRNA synthetase family. | 0.70155 | -2.8479 |
| **HJURP** | Holliday junction recognition protein | 0.99951 | -1.973 |
| **ENSCSAP00000008052\*** | Phosphoglycerate kinase | 0.0017661 | -0.39618 |
| TERF1**\*** | Telomeric repeat-binding factor; Binds the telomeric double-stranded 5'-TTAGGG-3' repeat | 0.93784 | -1.5771 |
| GLRX5 | Glutaredoxin 5 | 0.95094 | -1.113 |
| SNPH**\*** | Syntaphilin | 0.66985 | -2.1653 |
| SRCAP**\*** | Uncharacterized protein | 0.99944 | -2.3128 |
| LSM 7.00**\*** | Part of the LSM protein complex, involved in mRNA splicing and degradation. | 0.99944 | -2.1883 |
| ARPC2**\*** | The 34 kDa Arp2/3 subunit regulates actin branching. | 0.75875 | -2.0683 |
| ZNF529**\*** | Zinc finger protein 529 | 0.99942 | -1.5492 |
| ATP6AP2**\*** | ATPase H+ transporting accessory protein 2 | 0.86563 | -1.6058 |
| WDR18 | WD repeat domain 18 | 0.99881 | -2.3691 |
| RAB6B**\*** | RAB6B, member RAS oncogene family | 0.4886 | -1.0115 |
| HPCAL1**\*** | Hippocalcin like 1 | 0.67973 | -1.7986 |
| NARS2 | Asparaginyl-tRNA synthetase 2, mitochondrial. | 0.5074 | -1.6125 |
| FBXL5**\*** | F-box and leucine rich repeat protein 5 | 0.94768 | -1.951 |
| MRPS18A**\*** | Mitochondrial ribosomal protein S18A. | 0.9295 | -1.9903 |
| GNB1L | G protein subunit beta 1 like | 0.99532 | -2.6982 |
| NXT1**\*** | Nuclear transport factor 2 like export factor 1 | 0.89972 | -1.5923 |
| PDCD7**\*** | Programmed cell death 7 | 0.97934 | -1.6407 |
| ENSCSAP00000018398**\*** | Uncharacterized protein | 0.9546 | -1.5025 |
| LARS2**\*** | Leucyl-tRNA synthetase 2, mitochondrial; Belongs to the class-I aminoacyl-tRNA synthetase family | 0.99931 | -1.5895 |
| **APLF\*** | Aprataxin and PNKP like factor | 0.99931 | -1.234 |
| MRPL55**\*** | Mitochondrial ribosomal protein L55. | 0.99928 | -2.0511 |
| ARMC5**\*** | Armadillo repeat containing 5 | 0.97102 | -2.7791 |
| ENSCSAP00000017686**\*** | BHLH domain-containing protein | 0.99927 | -2.2582 |
| MAP6D1**\*** | MAP6 domain containing 1 | 0.99926 | -1.4817 |
| FTSJ3**\*** | FTSJ3 is a methyltransferase involved in pre-rRNA processing and 40S subunit formation. | 0.47135 | -2.1764 |
| MRPL39**\*** | Mitochondrial ribosomal protein L39 | 0.98754 | -2.3138 |

**<sup>a</sup>** The gene list excluded VAPA, CHPF2. ABCB6 from 7 d and SCML4 gene from 14 d, as LFC calculations were contradictory for different sgRNAs.
**<sup>b</sup>p-value** indicates the statistical significance of the observed change (smaller values mean stronger evidence).
**<sup>c</sup>LFC (log<sub>2</sub> fold change)** indicates the magnitude of mutant enrichment or depletion as compared to t0.
**\*** Represents genes which are significant in AFB1-treated samples but not in untreated control.
**Bold** indicates genes appearing at both 7 d and 14 d.

### Profiling C. sabaeus genome for genes that confer AFB_1_ sensitivity identifies CYP genes and those that function in apoptosis

We identified 91 targeted gene mutants, which were enriched in the t_7_ AFB_1_ exposed pool, and 95 genes, which were enriched in the t_14_ AFB_1_ exposed pool, which were not enriched in the corresponding DMSO alone exposure pools. As noted above, we define these gene products as necessary for AFB sensitivity, and when targeted for disruption, result in decreased AFB_1_ toxicity. Of these, targeted mutants in 60 genes were enriched in common in both t_7_ and t_14_ samples after exposure to AFB_1_, and 55 of these gene mutants were not enriched in the control exposure. We assessed the functional role and network of interactions of the entire set of 55 gene products, using the String tool (https://string-db.org/, **Szklarczyk et al., 2019**). The interactome of the 55 gene **(Figure 4)** revealed two major gene ontology (GO) groups, with the larger group involved in cell proliferation, cell death, and senescence signaling, including Jak-Stat signaling and p53, and the smaller group participated in toxin metabolism. We note that several of the first group, including *CDKN1A*, *TP53*, *STAT4*, and *SMARCA,* have been implicated in multiple cancers (**Bure and Nemtsova, 2023; Xu et al., 2025**). As expected, several gene products previously identified as playing a role in bioactivation of AFB_1_, including *CYP3A4*, *POR*, and *CYP3A7*. These data support a role for metabolic activation of AFB_1_ in VERO cell toxicity and a key role for cell proliferation and cell signaling proteins in mediating AFB_1_ cytotoxicity. While the majority of genes that confer AFB_1_ sensitivity are function in replicative senescence, apoptosis, and metabolic activation of AFB_1_, a subset of these genes also function in other GO biological processes, including the DNA damage response (*CDKN1A, TP53*), xenobiotic response (*TP53, CYP3A4, CYP3A7, POR*), and lipid hydroxylation (*CYP3A4, CYP3A7*). GO biological processes of all shared gene products that enhance or are required for AFB_1_ sensitivity are listed in **Table 3**.

**Figure 4:**
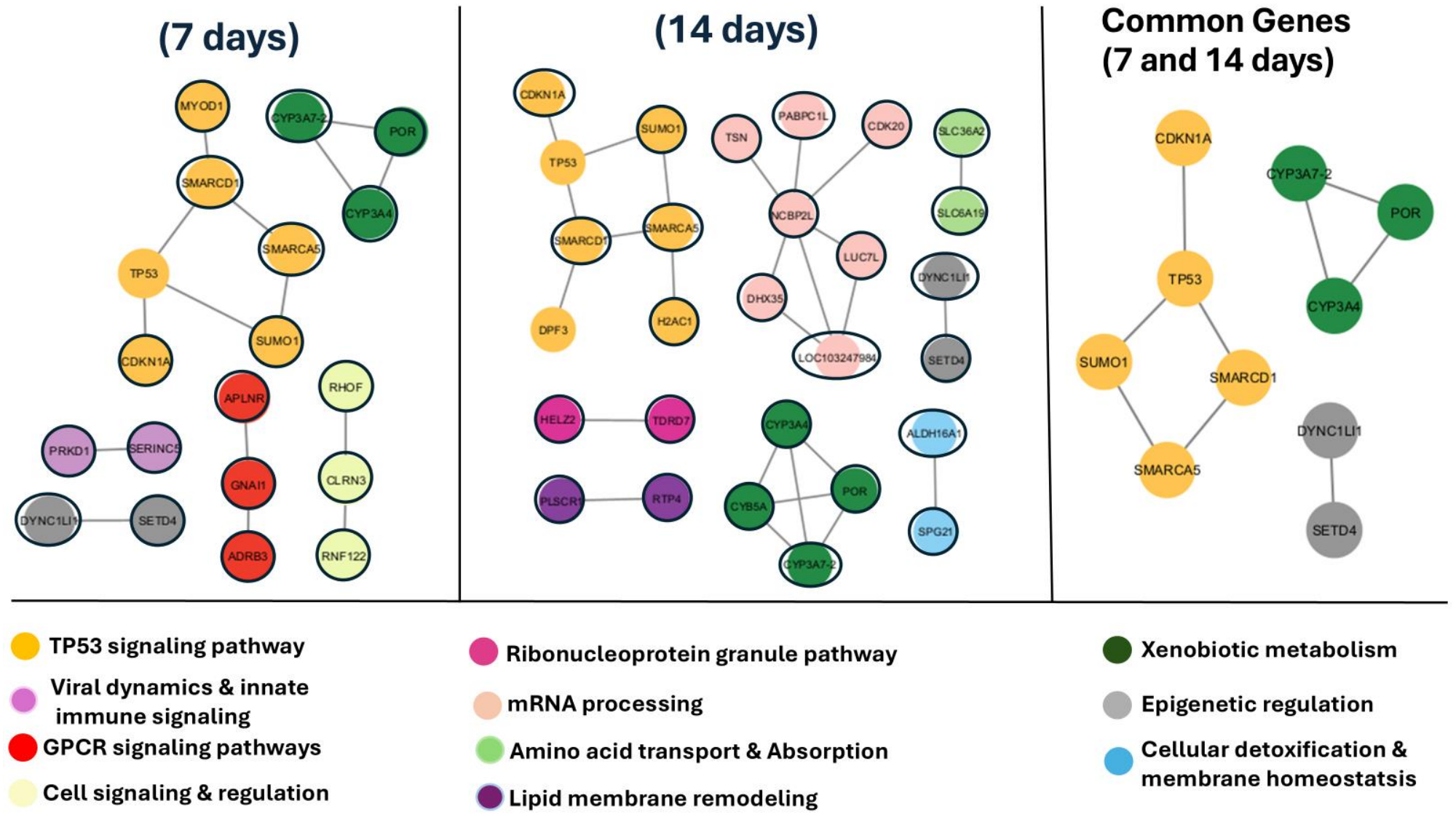
Interactome of genes that confer resistance to AFB_1_. The set identified at 7 d is shown at left, the set identified at 14 d in the middle, with common gene products shared between both time points at right. Nodes are color-coded according to their associated biological pathways: TP53 signaling pathway (yellow), xenobiotic metabolism (green), epigenetic regulation (dark gray), viral dynamics & innate immune signaling (light purple), GPCR signaling pathways (red), cell signaling & regulation (light yellow), cellular detoxification & membrane homeostasis (cyan), ribonucleoprotein granule pathway (pink), mRNA processing (peach), amino acid transport & absorption (light green), and lipid membrane remodeling (dark purple). Genes highlighted with dark black circles indicate genes which are significant for AFB_1_ treated samples but not significant for untreated(control).

**Table 3.** GO Biological Processes Groups for Genes that confer AFB1 Sensitivity.

| GO Term | Term description | Gene number<sup>a</sup> | Background Gene count<sup>b</sup> | Strength<sup>c</sup> | False discovery rate<sup>d</sup> | Matching Genes in Our Network (labels)<sup>e</sup> |
|---|---|---|---|---|---|---|
| GO:0070887 | Cellular response to chemical stimulus | 8 | 2414 | 0.77 | -2.9565 | SMARCD1, TP53, STAT4, CYP3A4, CYP3A7-2, POR, SMARCA5, SUMO1 |
| GO:0071466 | Cellular response to xenobiotic stimulus | 4 | 149 | 1.68 | -2.3292 | TP53, CYP3A4, CYP3A7-2, POR |
| GO:0034504 | Protein localization to nucleus | 3 | 176 | 1.48 | -2.0132 | CDKN1A, TP53, SUMO1 |
| GO:0051716 | Cellular response to stimulus | 10 | 5956 | 0.48 | -2.8152 | SMARCD1, CDKN1A, TP53, STAT4, CYP3A4, CYP3A7-2, POR, SMARCA5, STAT3, SUMO1 |
| GO:0070988 | Demethylation | 3 | 57 | 1.97 | -1.9318 | CYP3A4, CYP3A7-2, POR |
| GO:0002933 | Lipid hydroxylation | 2 | 7 | 2.71 | -1.6655 | CYP3A4, CYP3A7-2 |
| GO:0090400 | Stress-induced premature senescence | 2 | 8 | 2.65 | -1.4635 | CDKN1A, TP53 |
| GO:0006978 | DNA damage response, signal transduction by p53 class mediator resulting in transcription of p21 class mediator | 2 | 13 | 2.44 | -1.4112 | CDKN1A, TP53 |
| GO:0031325 | Positive regulation of cellular metabolic process | 7 | 2898 | 0.63 | -1.9784 | SMARCD1, CDKN1A, TP53, STAT4, POR, SMARCA5, SUMO1 |
| GO:0090399 | Replicative senescence | 2 | 16 | 2.35 | -1.5171 | CDKN1A, TP53 |

**<sup>a</sup> Gene number**: Number of genes from the query set annotated to the GO term.
**<sup>b</sup> Background gene count**: Number of genes annotated to the GO term in the background/reference set.
**<sup>c</sup> Strength**: Enrichment score = observed/expected ratio (a higher value indicates stronger enrichment).
**<sup>d</sup> False discovery rate (FDR)**: Adjusted p-value for multiple testing. Negative values may result from REVIGO’s (**Supek et al., 2011**) log-transformation of FDR (i.e., log<sub>10</sub>(FDR)).
**<sup>e</sup> Matching genes**: Genes from the query network mapping to the corresponding GO term.

### Profiling C. sabaeus genome for genes that confer AFB_1_ resistance identifies genes that function in mitochondrial gene expression and DNA replication

Similarly, 70 and 65 genes were identified from the t_7_ and t_14_, which were depleted in AFB_1_ treatment but did not appear depleted in the DMSO-treated cells. Mutants containing 32 targeted genes were depleted in both t_7_ and t_14_ of 200 nmol/L AFB_1_ exposure, of which 12 did not appear in either t_7_ or t_14_ controls. The interactome of these 12 genes is shown in **Figure 5**, and the major gene ontology groups are shown in **Table 4**. The major group of genes, which, when disrupted, resulted in greater sensitivity to AFB_1_, was largely involved in mitochondrial translation and function, suggesting a general functional requirement for mitochondria. Individual genes within these groups that did not appear in the control data sets included *MRPL36*, *MRPL39*, *MRPL42*, *MRPL53*, *MRPL55*, *MRPS9*, *MRPS14*, and *MRPS18a*; of these, *MRPS9* appeared in both t_7_ and t_14_ data sets. Smaller groups function in nuclear DNA replication (*MCM3*, *RFC1*) and non-homologous end joining repair (*APLF*) and DNA damage response; and disruptions targeting the corresponding genes did not appear as significant in control data sets. Additional genes in common in both t_7_ and t_14_ data sets include *MIS18* and *HJURP*, which function in chromosome segregation (**Nardi et al., 2016**). These data agree with previous observations that the mitochondrial organelle is a major target for AFB_1_-associated toxicity (**Niranjan et al., 1982**).

**Figure 5:**
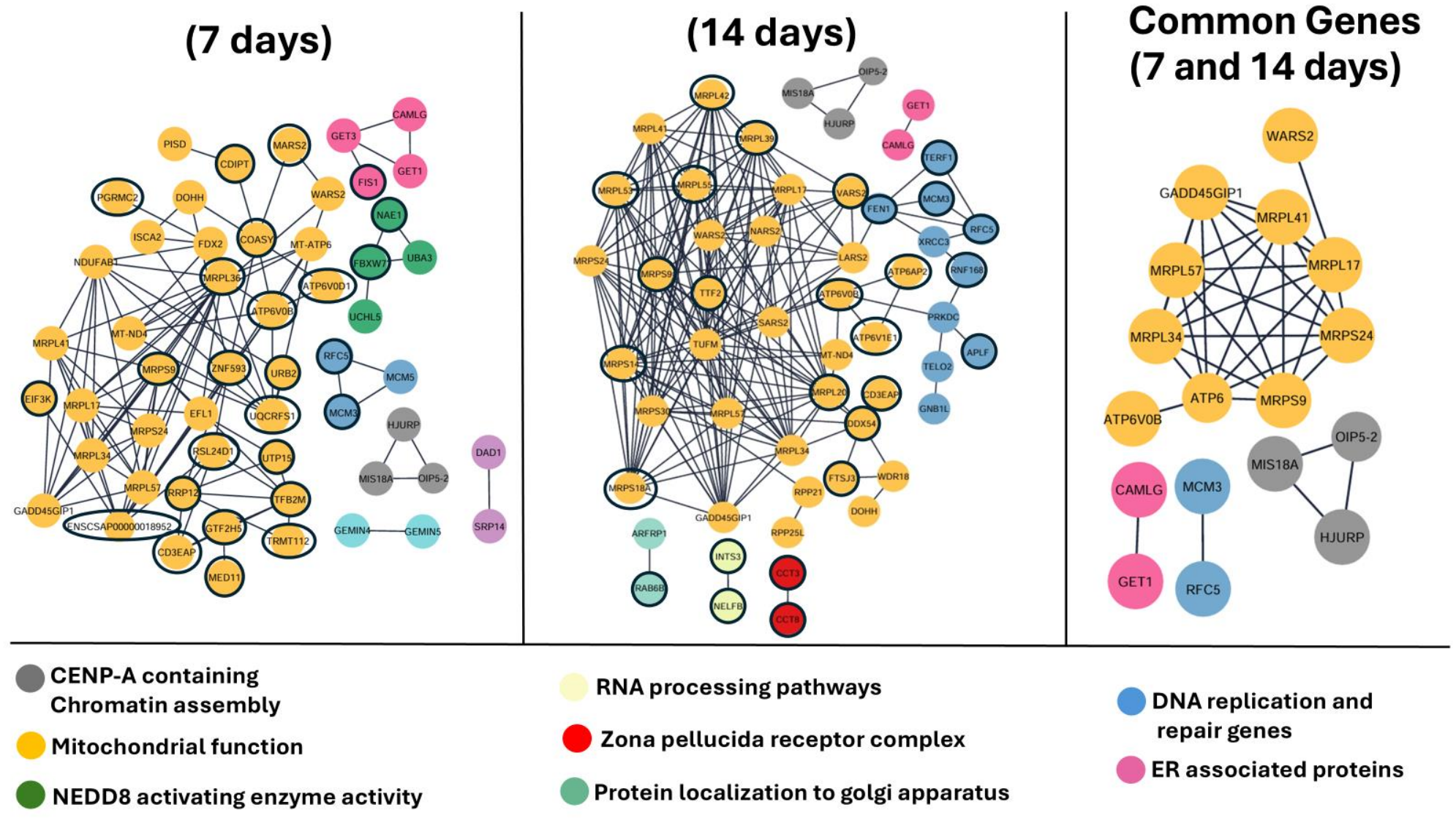
Interactome of genes that confer sensitivity to AFB_1_. The set identified at 7 d is shown at left, the set identified at 14 d in the middle, with common gene products shared between both time points at right. Nodes are color-coded according to their associated biological pathways: major cluster of genes with mitochondrial function (yellow), NEDD8 activating enzyme activity (green), RNA processing pathways (purple), zona pellucida receptor complex (red), protein localization to Golgi apparatus (blue), CENP-A containing chromatin assembly (dark grey), DNA replication and repair genes, ER associated proteins (pink). Genes highlighted with dark black circles indicate genes which are significant for AFB_1_ treated samples but not significant for untreated (control).

**Table 4.** GO Biological Processes Groups for Genes that Confer AFB1 Resistance.

| GO Term | Term description | Observed gene count<sup>a</sup> | Background gene count<sup>b</sup> | Strength<sup>c</sup> | False discovery rate<sup>d</sup> | Matching genes in our network (labels)<sup>e</sup> |
|---|---|---|---|---|---|---|
| GO:0032543 | Mitochondrial translation | 7 | 97 | 1.69 | -5.8239 | MRPS9, MRPS24, MRPL41, MRPL57, ATP6, WARS2, GADD45 |
| GO:0010467 | Gene expression | 17 | 2086 | 0.75 | -5.7423 | WARS2, MRPL17, MRPL41, MRPL34, MRPL57, MRPS24, MRPS9, ENSCSAP00000018492, CD3EAP, CRCP, GEMIN5, GADD45GIP1, NAA10, TRMT112, RPP21, DOHH, INTS3 |
| GO:0006412 | Translation | 10 | 484 | 1.15 | -5.6003 | WARS2, MRPL17, MRPL41, MRPL34, MRPL57, MRPS24, MRPS9, ENSCSAP00000018492, GADD45GIP1, GEMIN5 |
| GO:0009059 | Macromolecule biosynthetic process | 13 | 1398 | 0.8 | -4.5467 | WARS2, MRPL17, MRPL41, MRPL34, MRPL57, MRPS24, MRPS9, ENSCSAP00000018492, GADD45GIP1, GEMIN5, CD3EAP, TELO2, CRCP |
| GO:0043170 | Macromolecule metabolic process | 22 | 5731 | 0.42 | -5.0830 | WARS2, MRPL17, MRPL41, MRPL34, MRPL57, MRPS24, MRPS9, ENSCSAP00000018492, GADD45GIP1, GEMIN5, CD3EAP, TELO2, CRCP, DOHH, APLF, NAA10, RFC5, MCM3, TRMT112, RPP21, CAMLG, INTS3 |
| GO:0034080 | CENP-A containing chromatin assembly | 3 | 8 | 2.41 | -3.4202 | MIS18A, OIP5-2, HJURP |
| GO:0009058 | Biosynthetic process | 13 | 2417 | 0.6 | -4.4225 | WARS2, MRPL17, MRPL41, MRPL34, MRPL57, MRPS24, MRPS9, ENSCSAP00000018492, GADD45GIP1, GEMIN5, DOHH, CD3EAP, CRCP, |
| GO:0044238 | Primary metabolic process | 22 | 7074 | 0.33 | -2.3565 | WARS2, MRPL17, MRPL41, MRPL34, MRPL57, MRPS24, MRPS9, ENSCSAP00000018492, GADD45GIP1, GEMIN5, CD3EAP, TELO2, CRCP, DOHH, APLF, NAA10, RFC5, MCM3, TRMT112, RPP21, INTS3, ENSCSAP00000008052 |
| GO:0044237 | Cellular metabolic process | 21 | 6445 | 0.35 | -2.3468 | WARS2, MRPL17, MRPL41, MRPL34, MRPL57, MRPS24, MRPS9, ENSCSAP00000018492, GADD45GIP1, CAMLG, APLF, RPP21, RFC5, MCM3, INTS3, GEMIN5, TRMT112, CRCP, TELO2, CD3EAP, ENSCSAP00000008052 |
| GO:0090304 | Nucleic acid metabolic process | 11 | 2136 | 0.55 | -1.3288 | CD3EAP, GEMIN5, MCM3, RFC5, CRCP, APLF, TRMT112, RPP21, TELO2, WARS2, INTS3 |

<sup>a</sup> **Observed gene count**: Number of genes from the query dataset annotated to the GO term.
<sup>b</sup> **Background gene count**: Total number of genes annotated to the GO term in the background reference set.
<sup>c</sup> **Strength**: Enrichment score, defined as the observed/expected ratio. Higher values indicate stronger enrichment.
<sup>d</sup> **False discovery rate (FDR)**: Adjusted p-value for multiple testing. Negative values result from REVIGO’s log-transformation of the FDR (log<sub>10</sub> scale).
<sup>e</sup> **Matching genes**: Genes from the query dataset that map to the corresponding GO term

### AFB_1_ adducts are found in mitochondrial DNA, increase with exposure time, and accumulate more than in genomic DNA

The diverse mitochondrial gene disruptions associated with increased AFB_1_ sensitivity led us to consider if AFB_1_ could directly impact mitochondrial function through mitochondrial DNA adduct formation. We measured mitochondrial AFB_1_-associated DNA adducts (Figure 2) and observed an increase in the total number of mitochondrial AFB_1_-associated DNA adducts in a time-dependent manner (P < 0.05). At early time points (2 h to 4 h), mitochondrial AFB_1_-adduct levels were low. While no consistent difference was observed across all adduct types at 2 h, genomic DNA showed significantly higher adduct levels at 4 h (P < 0.05). However, after 16 h exposure, mitochondrial DNA showed higher levels of total adducts (P < 0.01), along with a significant increase in trans-AFB_1_-FapyGua adducts (P < 0.01). At later time points (36 h to 72 h), mitochondrial DNA adducts were consistently higher than genomic DNA adducts, with highly significant differences observed (P < 0.001). During this period, there was also a significant increase in both trans-AFB_1_-FapyGua and AFB_1_-N^7^-Gua adducts in mitochondrial DNA compared to genomic DNA (P < 0.01), although AFB_1_-FapyGua remained the dominant and more persistent adduct type. At 72 h, there were approximately 3.9-fold higher levels of total AFB_1_-associated DNA adducts in mitochondrial DNA compared to genomic DNA (P < 0.001). These data indicate that mitochondrial DNA accumulates AFB_1_-associated DNA adducts to a greater extent over time compared to genomic DNA, with the difference becoming more pronounced at later exposure periods.

### Inhibiting mitochondrial electron transport reduces AFB_1_ resistance

To validate that mitochondrial function is important for AFB_1_ resistance, we pretreated cells for 24 h with 25 nmol/L rotenone, an inhibitor of electron transport from NADH to ubiquinone **(for review, see Tat et al., 2024).** We then exposed cells to 0 nmol/L to 200 nmol/L AFB_1_ (**Figure 6**) and measured cell viability at 6 d, 10 d, and 14 d. The data show that rotenone increased sensitivity when cells were exposed to AFB_1_ concentrations of 25 nmol/L or higher, compared to untreated cells at all time exposures. The differential between rotenone-untreated cells and rotenone treated cells was particularly apparent for 100 nmol/L AFB_1_ exposure, where the differential is approximately 50 %. These studies show that mitochondrial function, specifically electron transport, likely plays a significant role in conferring AFB_1_ resistance.

**Figure 6.**
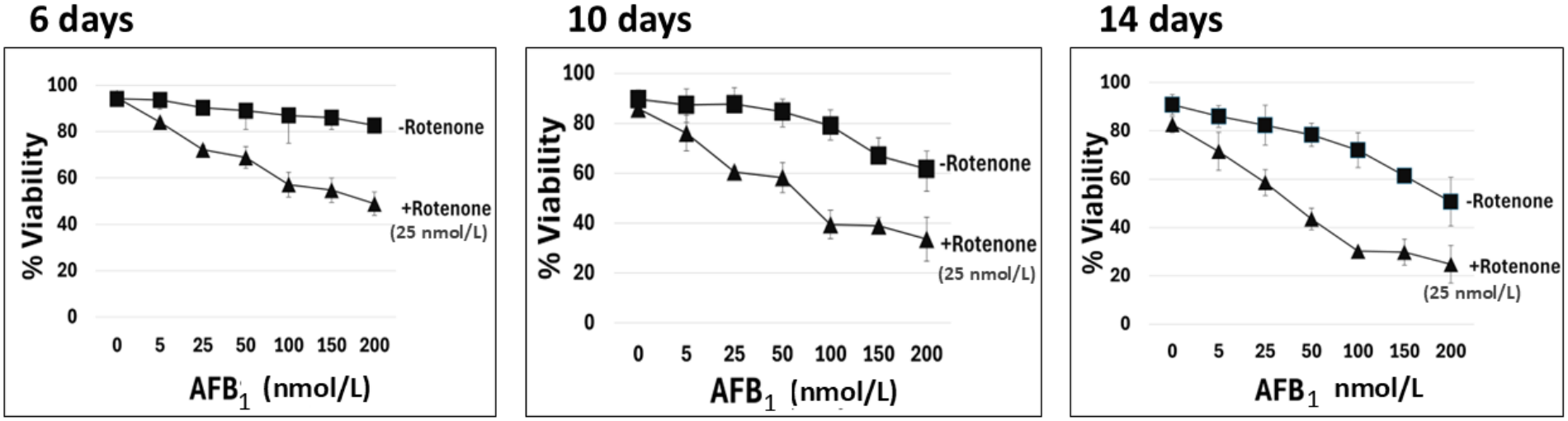
Rotenone pre-treatment sensitizes VERO cells to AFB_1_-induced cytotoxicity. VERO cells were exposed to increasing concentrations of AFB_1_ for 6 d, 10 d, or 14 d with or without pre-treatment with 25 nmol/L rotenone for 24 h. Cell viability was assessed by trypan blue exclusion. Rotenone enhanced AFB_1_-induced cell death in a dose- and time-dependent manner. Data represent the mean ± SEM (n = 3, biological replicates).

### AFB_1_ disrupts mitochondrial potential concurrently with mitochondrial DNA adduct formation

To assess if AFB_1_ exposure interferes with mitochondrial function, we qualitatively detected mitochondrial potential (MP) using MitoTracker Red, which depends on MP for mitochondrial accumulation (**Figure 7**). After 6 h of AFB_1_ exposure, reduced fluorescence was noticed for 25 nmol/L exposure, and only faint fluorescence was detected after 200 nmol/L exposure. After 24 h of AFB_1_ exposure, fluorescence was barely detectable after 25 nmol/L exposure and essentially abolished at higher exposures. These data indicate that AFB_1_ rapidly blocks mitochondrial potential in a period corresponding to the accumulation of mitochondrial DNA adducts.

**Figure 7.**
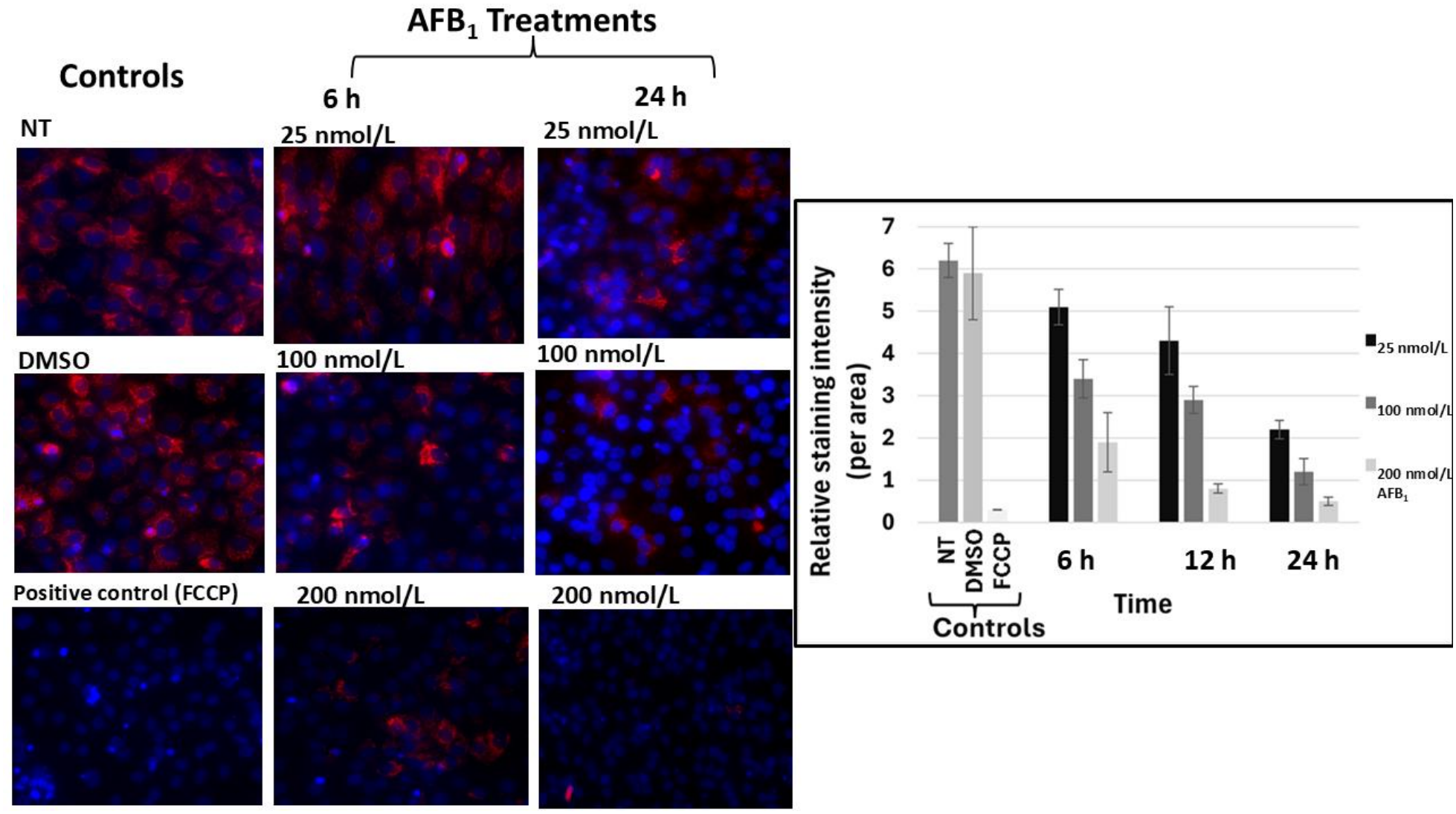
Assessment of mitochondrial membrane potential (MMP) in VERO cells treated with AFB_1_. Cells were treated with increasing concentrations of AFB_1_ (25 nmol/L, 100 nmol/L, 200 nmol/L) for 6 h, 12 h, and 24 h, followed by staining with MitoTracker CMX ROS (red) and 4′,6-diamidino-2-phenylindole (DAPI, blue) for nuclei visualization. Non-treated (NT) and DMSO-treated controls at 24 h show intact MMP, while the positive control, the mitochondrial uncoupler, carbonyl cyanide p-trifluoromethoxyphenylhydrazone (FCCP) demonstrates MMP dissipation. AFB_1_ treatment resulted in a dose- and time-dependent reduction in MMP, as indicated by decreased red fluorescence compared to controls (NT and DMSO). Data represent mean ± SEM (n = 3, biological replicates).

## DISCUSSION

In this manuscript, we characterized AFB_1_ activation in VERO-E6 cells and identified genes that confer either AFB_1_ resistance or sensitivity in the VERO-E6 cell line using the Vervet library. Our studies support the following conclusions. First, AFB_1_ sensitivity of VERO-E6 cells to AFB_1_ is conferred by expression of CYP genes, including *CYP3A4* and *CYP3A7*, as expected, while a second set of genes that confer sensitivity is involved in apoptosis and senescence. Second, the mitochondria are a main target of AFB_1_-mediated toxicity, and thus mitochondrial functions are key to maintaining AFB_1_ resistance. Minor target groups included genes that participate in DNA replication and DNA repair (NHEJ). While mitochondrial functions have been previously noted, the unique observations in this manuscript are the persistence of AFB_1_-associated mitochondrial DNA adducts and the rapidity with which mitochondrial function is disrupted by AFB_1_ exposure. Third, several genes that were identified in our screen have been identified in other screens used to profile eukaryotic genes that confer AFB_1_ resistance, thus underscoring the importance of these shared genes (**St. John et al., 2020**). We discuss these findings from the viewpoint of how AFB_1_ is associated with liver cancer. We contrast these results with screens that were performed in budding yeasts and the limitations of the screening strategy.

Our results, indicating that CYP3A4 and CYP3A7 confer AFB_1_ sensitivity, support AI-generated modeling that both CYP-encoded proteins assume the correct three-dimensional structure, which can favorably bind and metabolically activate AFB_1_, as has been suggested for the corresponding human proteins (**Sangwan, et al., 2026**). CYP3A7 is expressed predominantly in the human fetus; however, a sample of adult human livers indicates that approximately 10 % of these livers express CYP3A7 **(Sim et al, 2005).** Human CYP3A7 can metabolically activate AFB_1_, as shown in a humanized transgenic mouse model **(Li et al., 1997),** Fetal expression is suggested to lead to adverse fetal development in pregnant women exposed to AFB_1_ **(Gorain et al. 2025).** While the exact cytotoxic mechanisms have yet to be fully elucidated, suggested mechanisms by which CYP3A7-generated AFB_1_ metabolites cause cytotoxicity include protein and DNA adducts, glutathione depletion, and epigenetic changes in gene expression.

Distinct sets of genes encoding gene products conferring AFB_1_ sensitivity participate in regulating senescence and apoptosis, as shown in Figure 4. Notably, some identified gene products, such as SUMO1, CDKN1A, and SMARCA5, play roles in mediating TP53 associated apoptosis **(Sekar et al., 2016),** while others, including SMARCD1, a chromatin modifying factor, inhibit apoptosis **(Chen et al., 2023).** While the specific functional role of some gene products is unclear, the overall functional groups identified suggest that inhibiting apoptosis is an important mechanism in conferring AFB_1_ resistance.

Genes that participate in mitochondrial functions were the most representative of all genes that confer resistance. A likely major contributing factor is that VERO cells rely on oxidative metabolism for about 40 % of their growth **(Mingo-Casas et al., 2023)** and that AFB_1_ exposure *per se* decreases mitochondrial function (Figure 7). Thus, cells exhibiting defective mitochondrial functions are at a growth disadvantage when exposed to AFB_1_ compared to mitochondrial proficient cells. Further studies are necessary to show whether knocking down individual mitochondrial genes has equivalent effects on decreasing mitochondrial function. The importance of individual MRP genes identified in our study, including *MRPS9* and *MRPL55*, is that overexpression or amplification of these genes, respectively, is correlated with HCC and, in the case of *MRPS9*, less overall patient survival **(Zhao et al., 2024).** While previous studies performed in HepG2 cells suggest that mitochondrial functions are important in conferring AFB_1_ resistance **(Moloi et al., 2024),** the concentrations used in our studies were considerably lower than those in previous studies. In addition, HepG2 cells have lower levels of CYP gene expression **(Moloi et al., 2024).** Together, this study suggests both an important role of mitochondrial function in AFB_1_ resistance and mitochondrial DNA as a significant target of AFB_1_ adduct formation with likely considerable functional consequences.

While other investigators have noted that mitochondrial function is important for AFB_1_ tolerance **(Bhat et al. 1982)** and that mitochondrial DNA is targeted by AFB_1_ **(Niranjan, 1982),** we note unique observations derived from our study. First, by quantifying AFB_1_-associated DNA adducts, we demonstrated that AFB_1_-N^7^-Gua adduct persists for a longer period in mitochondrial DNA than in the genomic DNA. A contributing factor is that AFB_1_-N^7^-Gua is preferentially repaired by NER **(Wu et al. 2024),** which is lacking in the mitochondria **(Clayton et al., 1974).** While BER enzymes repair oxidative DNA damage, the role of these enzymes, such as NEIL1, in repairing mitochondrial AFB_1_-DNA adducts is still undefined. Second, CYP transcriptional expression is induced in VERO E6 by AFB_1_ exposure (Figure 3), suggesting that continual AFB_1_ exposure results in more bioactivation, which contributes to a higher level of adducts with more exposure time. Whether these adducts are more prevalent at particular mitochondrial loci or how these adducts increase mitochondrial mutations requires further study.

While our study identified relatively few DNA repair genes, we did identify genes that are important in DNA replication. One possible explanation for the paucity of DNA repair genes is that there are redundant DNA repair pathways that confer AFB_1_ resistance, and thus the knockout of one gene may be phenotypically silent **(St. John et al., 2020).** In contrast, several gene products that confer AFB_1_ resistance were identified that promote DNA replication, such as MCM3 and FEN1, and that repress replication, such as PCGF1. MCM3 and FEN1 are also multifunctional and thus could confer AFB_1_ resistance by multiple mechanisms. FEN1 plays an important role in the processing of Okazaki fragments not only in genomic DNA but also in mitochondrial DNA, and it is also required for BER of oxidized bases in human mitochondria **(Liu et al., 2008).** Because mitochondrial DNA repair relies on BER mechanisms, FEN1 may have an important function in repairing AFB_1_-associated mitochondrial DNA adducts **(Liu et al., 2008, Kalifa et al., 2009).** Thus, further studies are required to determine whether FEN1-deficiencies increase the number of mitochondrial AFB_1_ DNA adducts. In addition, in a previous screen performed in humanized budding yeast **(St John, et al., 2020),** a major group of genes required for AFB_1_ resistance were DNA repair genes, and these included *MCM3*, *RAD27*, and *RFC3*, which are orthologs to the *C. sabeus* and *H. sapiens MCM3*, *RAD27*, and *RFC3.* These studies thus underscore the importance of these genes in conferring AFB_1_ resistance in eukaryotic cells.

Our studies provide a plausible mechanism by which AFB_1_-associated targets may be linked to liver cancer and liver injury (Figure 8). First, interfering with mitochondrial function in liver cells, which depend on oxidative phosphorylation as a major energy source, could result in cytotoxicity. Hepatic cell death, in turn, promotes replication of neighboring stem cells, which may already harbor genomic or mitochondrial mutations due to AFB_1_ exposure and lead to increased likelihood of tumor formation over time. Second, low dose AFB_1_ may not only cause genomic mutations but also, third, cause mitochondrial mutations, and mitochondrial mutations bearing the AFB_1_-associated signature have been found among a subset of HCC patients **(Elliott et al., 2008).** Together, these three distinct mechanisms, combining mitochondrial mediated cytotoxicity with genomic and mitochondrial genotoxicity, could combine to promote liver disease and liver cancer in exposed individuals. Further, our work highlights the need for further study to elucidate the full spectrum of AFB_1_-associated mitochondrial DNA damage and its role in liver disease and cancer. These findings also suggest a reevaluation of the role of mitochondrial DNA damage, particularly by adduct forming xenobiotics, in the pathophysiology of exposure-related disease, including but not limited to cancer, is warranted. As the mitochondria provide the energy to maintain cellular function and homeostasis, long term exposure to mycotoxins, or other mitochondrial impacting toxins, could have multiple secondary effects.

**Figure 8.**
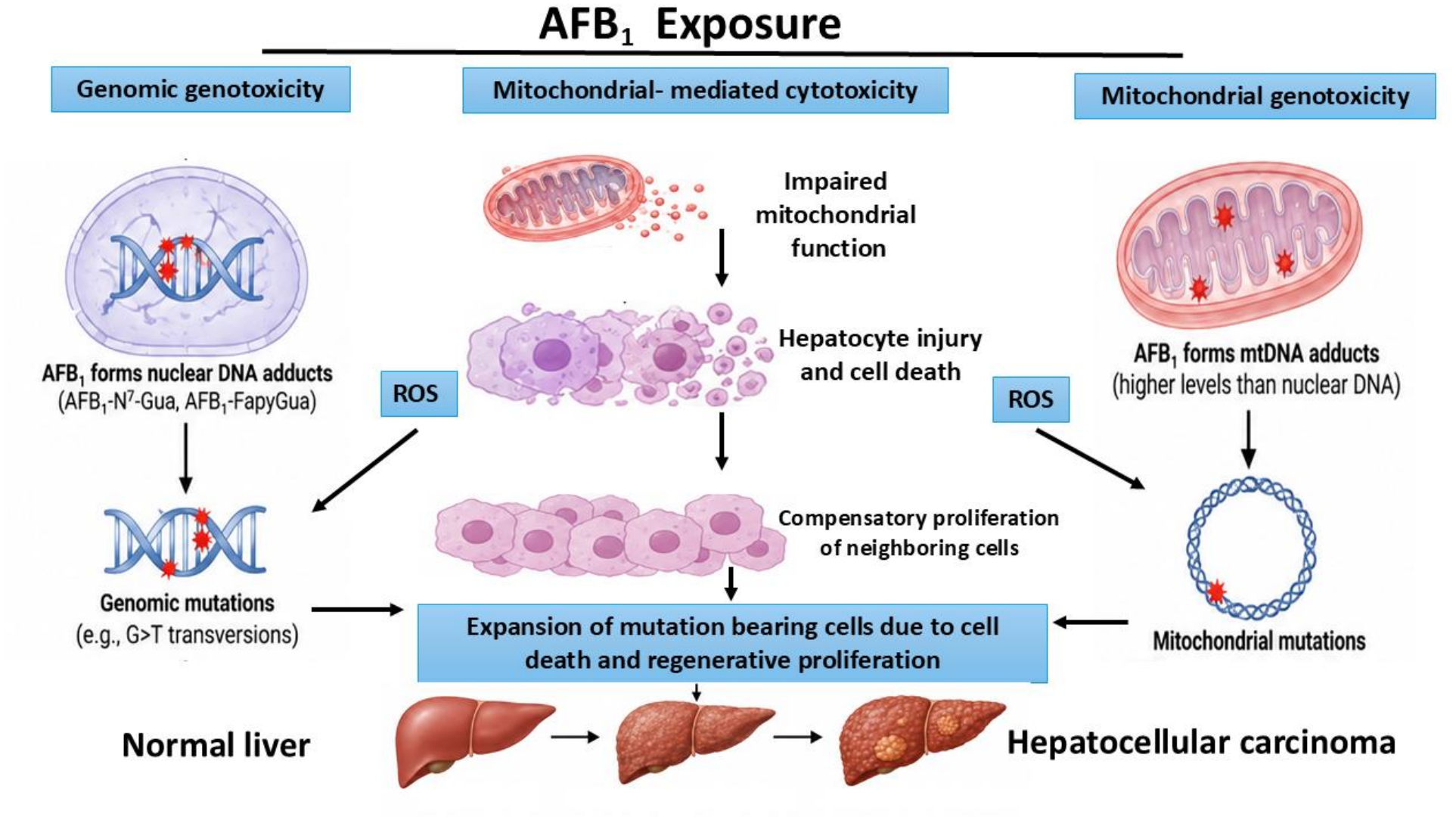
Proposed mechanistic model linking AFB_1_-induced cytotoxicity and genotoxicity to liver injury and hepatocellular carcinoma (HCC). In this model, AFB_1_ exposure contributes to liver carcinogenesis through three interconnected mechanisms: genomic genotoxicity, mitochondrial-mediated cytotoxicity, and mitochondrial genotoxicity. AFB_1_-induced nuclear and mitochondrial DNA adducts are mutagenic, while impaired mitochondrial function increases reactive oxygen species (ROS) and thus contributes to hepatocyte injury and cell death. Subsequent compensatory proliferation promotes expansion of mutant cells, leading to HCC development.

In summary, we have shown that mitochondrial function is targeted by AFB_1_ and that mitochondrial DNA accumulates AFB_1_-associated DNA adducts at a faster rate than does genomic DNA. In turn, mitochondrial membrane potential is greatly reduced after AFB_1_ exposure. The role of mitochondrial DNA adducts in environmentally-mediated disease requires further consideration.

## SUPPLEMENTARY DATA

Supplementary data are available at Toxicological Sciences online.

## ACKNOWLEDGEMENTS

The authors thank Dr. J. Andre Melendez for providing reagents to measure the mitochondrial membrane potential.

## NIST Disclaimer

Certain equipment, instruments, software, or materials are identified in this paper in order to specify the experimental procedure adequately. Such identification is not intended to imply recommendation or endorsement of any product or service by NIST, nor is it intended to imply that the materials or equipment identified are necessarily the best available for the purpose. This work with the Project no. MML-16–0016 and with the Material Transfer Agreement no. MTA-16–0016 between The State University of New York at Albany (University at Albany) and NIST was reviewed and approved by the Office of Technology Transfer of the University at Albany and the Technology Partnership Office of NIST.

---

**Supplementary Figure 1:**
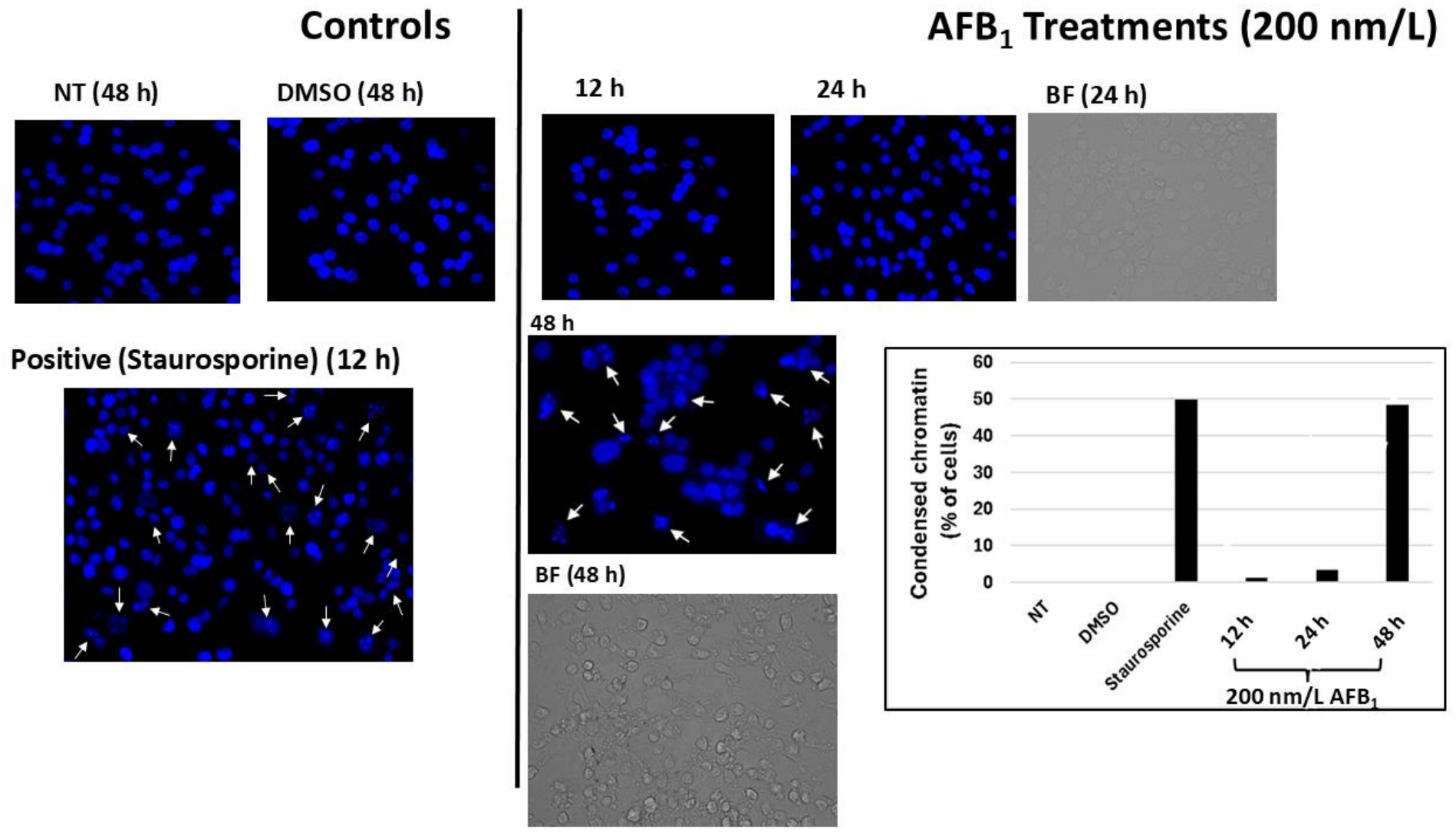
AFB_1_-induced chromatin condensation in VERO cells. VERO cells were treated with 200 nmol/L AFB_1_ for 12 h, 24 h, and 48 h, with untreated (NT) and DMSO-treated cells as negative controls, and 1 µmol/L staurosporine as a positive control for apoptosis. Chromatin condensation (white arrows) was absent in NT and DMSO controls at all time points, and in AFB_1_-treated cells up to 24 h. Staurosporine treatment induced chromatin condensation within 12 h. AFB_1_ exposure resulted in marked chromatin condensation at 48 h, indicating apoptosis induction. Hoechst stain labels nuclear DNA (blue). Quantification (right) was performed by scoring condensed nuclei in 150 cells per sample, expressed as the percentage of total cells.

**Supplementary Figure 2:**
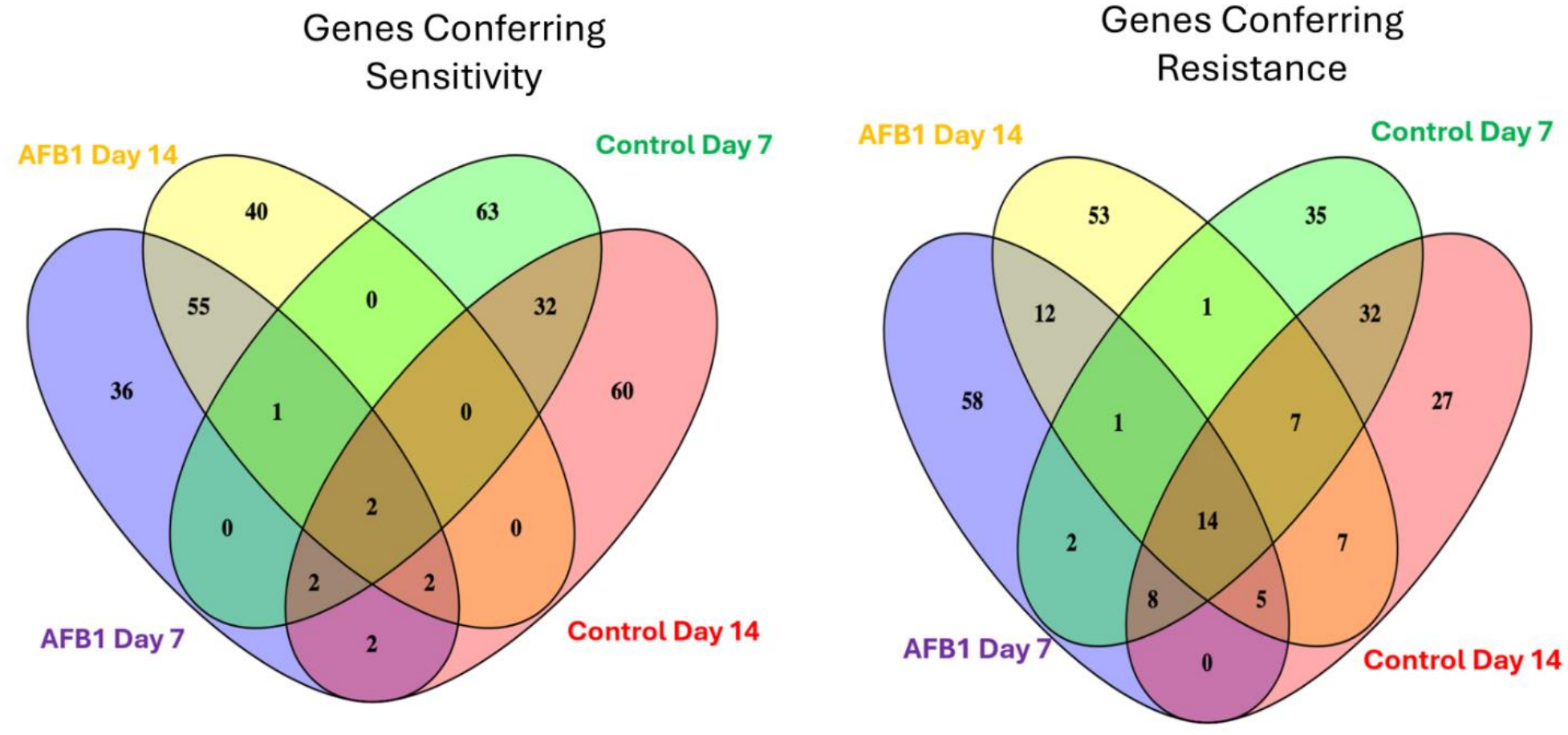
Venn diagram showing the overlap of genes conferring sensitivity and resistance following AFB_1_ exposure. Genes identified following 7 d and 14 d AFB_1_ exposure were compared with time-matched vehicle (DMSO) controls. The left panel represents genes conferring sensitivity, and the right panel represents genes conferring resistance. Purple, yellow, green, and red represent AFB_1_ Day 7, AFB_1_ Day 14, Control Day 7, and Control Day 14, respectively. Numbers in overlapping regions indicate genes shared among the corresponding conditions. The complete list of genes in each category is provided in the Supplementary Table 4.

